# A Stalk-Truncated Nipah Virus G Immunogen Elicits Durable Neutralizing Antibody Responses in Thermostable Protein and mRNA-LNP Vaccine Platforms

**DOI:** 10.64898/2026.12.18.775405

**Authors:** Manish Nag, Chanchal Sharma, Raju S Rajmani, Riya Sah, Monica Thakur, Sourav Baidya, Megha Seetharam, Sreelekshmy Mohandas, Pragya Dhruv Yadav, Randhir Singh, Rajesh P Ringe, Mrinmoy De, Raghavan Varadarajan

## Abstract

Nipah virus (NiV) is a highly pathogenic bat-associated zoonotic virus responsible for recurrent outbreaks in South and Southeast Asia. It remains a WHO priority pathogen, with no licensed vaccine. Although both attachment (G) and fusion (F) glycoproteins have been explored as vaccine antigens, the relative contributions of each to protective immunity remain unclear, and recombinant G production is limited by low yield. Here, we engineered head domain-focused G immunogens for recombinant protein and mRNA-LNP vaccine platforms. A stalk-truncated construct (NsGdel; residues 97–146 deleted) showed improved protein yield (98 mg/L), retained thermal stability, and, in the mRNA-LNP format, exhibited reduced mRNA length, enhanced hydrolytic stability, and increased in vitro expression. In mice, NsGdel elicited significant neutralizing antibody responses after a single immunization, unlike F-only or clinically evaluated prefusion F-G (PreF/G) mRNA-LNP formulations. Following boosting, it induced neutralization of a heterologous, recently circulating Indian NiV isolate, with titres comparable to those elicited by F-only and G-plus-F formulations. Except for F-specific CD8⁺IFN-γ⁺ responses, inclusion of F-based immunogens provided no consistent additional advantage in the T-cell responses evaluated. In summary, we identify a stalk-truncated G immunogen as a promising candidate for further development in both protein subunit and mRNA vaccine platforms.

## Introduction

Nipah virus (NiV) is a member of the Henipavirus genus within the Paramyxoviridae family and is classified as a biosafety level 4 (BSL-4) pathogen [1]. NiV is a bat-borne zoonotic virus with a single-stranded, negative-sense RNA genome and is associated with high case fatality rates ranging from 50% to 100% in humans [2]. Based on genetic divergence, NiV is broadly categorized into two major lineages: the Malaysia strain (NiV-M) and the Bangladesh strain (NiV-Bd). The first recognized outbreak of the NiV Bangladesh lineage occurred in 2001, and recurrent outbreaks have been reported since then (WHO, 2023). Transmission primarily occurs through direct contact with infected animals or human-to-human spread. Clinical manifestations include severe respiratory illness and fatal encephalitis. Nipah virus and other henipaviruses are included among the priority pathogens identified for research and development in emergency contexts [3]. To date, there are no approved human vaccines or therapeutics for use in people against Nipah infections [4].

NiV utilizes the transmembrane protein tyrosine kinases ephrin-B2 and ephrin-B3 as receptors on the host cell surface. The virus enters into host cells by fusion of the viral membrane and the host plasma membrane through the concerted action of an attachment (G) glycoprotein and a fusion (F) glycoprotein. Both G and F protein, abundantly present on the viral surface are the major targets of the humoral immune response. Notably, most neutralizing antibodies are generated against the G protein, especially against the head domain [5,6]. Accordingly, several vaccine platforms have been developed using the G protein as the primary immunogen. These include subunit vaccines [7–10], nanoparticle vaccines [11,12], mRNA-LNPs [13–15], live attenuated [16,17] as well as viral vector-based approaches [18,19] based on either NiV-G protein or closely related Hendra Virus (HeV) G protein.

To enhance the induction of sterilizing immunity against NiV, the NiV-F protein has been incorporated as an additional immunogen in vaccine formulation [5,20–23]. To date, only one such candidate incorporating the F protein as an additional immunogen has advanced to clinical evaluation: mRNA-1215, an mRNA-LNP vaccine encoding a soluble chimeric prefusion F-G (PreF/G) immunogen [NCT05398796]. While this represents a promising vaccine candidate, the genetic fusion of F and G into a single construct increases mRNA length, which may adversely affect its stability and also makes it hard to retain the native oligomeric state of both immunogens together.

In this study, a truncated NiV-G protein-based immunogen is designed in both mRNA (mRNA-Gdel) and protein (NsGdel) formats, to enable comparison of both vaccine platforms. We find that this design substantially enhances protein yield relative to the full ectodomain (NsG) and other previously reported G-protein-based constructs [20] without compromising thermal stability, while also reducing mRNA length and improving hydrolytic stability. The humoral immune response to this construct, both as a standalone immunogen and in combination with prefusion-stabilised F protein-based immunogens (mRNA-PF or sPF) was evaluated in a mouse model. The stalk-truncated NiV G protein immunogen alone elicited higher neutralizing antibody titers against NiV than the reference chimeric mRNA-LNP PF-G vaccine after a single immunization, and inclusion of an F protein-based immunogen did not confer any appreciable enhancement in neutralizing responses following booster immunization.

## Materials and Methods

See the supplementary materials for details of materials and methods used.

## Results

### Design of various soluble G and F protein-based immunogens

To evaluate the contribution of individual surface glycoproteins to immunogenicity, a series of G and F protein-based immunogen constructs was designed. The full-length G protein exists as a tetramer on the viral surface and is composed of the transmembrane region, stalk, neck, linker and the head domains (Fig.1A) [24,25]. The transmembrane region was removed to generate the soluble ectodomain of G protein (NsG) (Fig.1B). The head domain is the most immunodominant region of the G protein and is the primary target of the majority of serum neutralizing antibodies[24,26]. To generate head domain-focused immunogens, several truncated variants of the NiV G protein were designed. The globular head domain spans residues 177-602. To investigate the contribution of the stalk, neck, and linker regions to protein expression, stability, and immunogenicity, a series of constructs incorporating varying extents of these upstream domains in conjunction with the head domain were generated. (Fig.S1). Structural studies indicate that residues 97-146 within the stalk domain form a four-helix bundle that stabilizes the tetrameric assembly of the G protein. To assess the functional significance of this oligomerization domain, an additional construct (NsGdel), was generated by specifically deleting residues 97-146 while retaining the remainder of the protein. (Fig. 1C) [24]. As all truncated constructs lack this region, they are not expected to adopt a tetrameric state. To impose tetramerization, a heterologous tetramerization domain, tetrabrachion (TB), was fused to the soluble protein constructs (Fig.1B); this domain has been previously employed to generate soluble tetrameric proteins [27,28].

**Fig.1:**
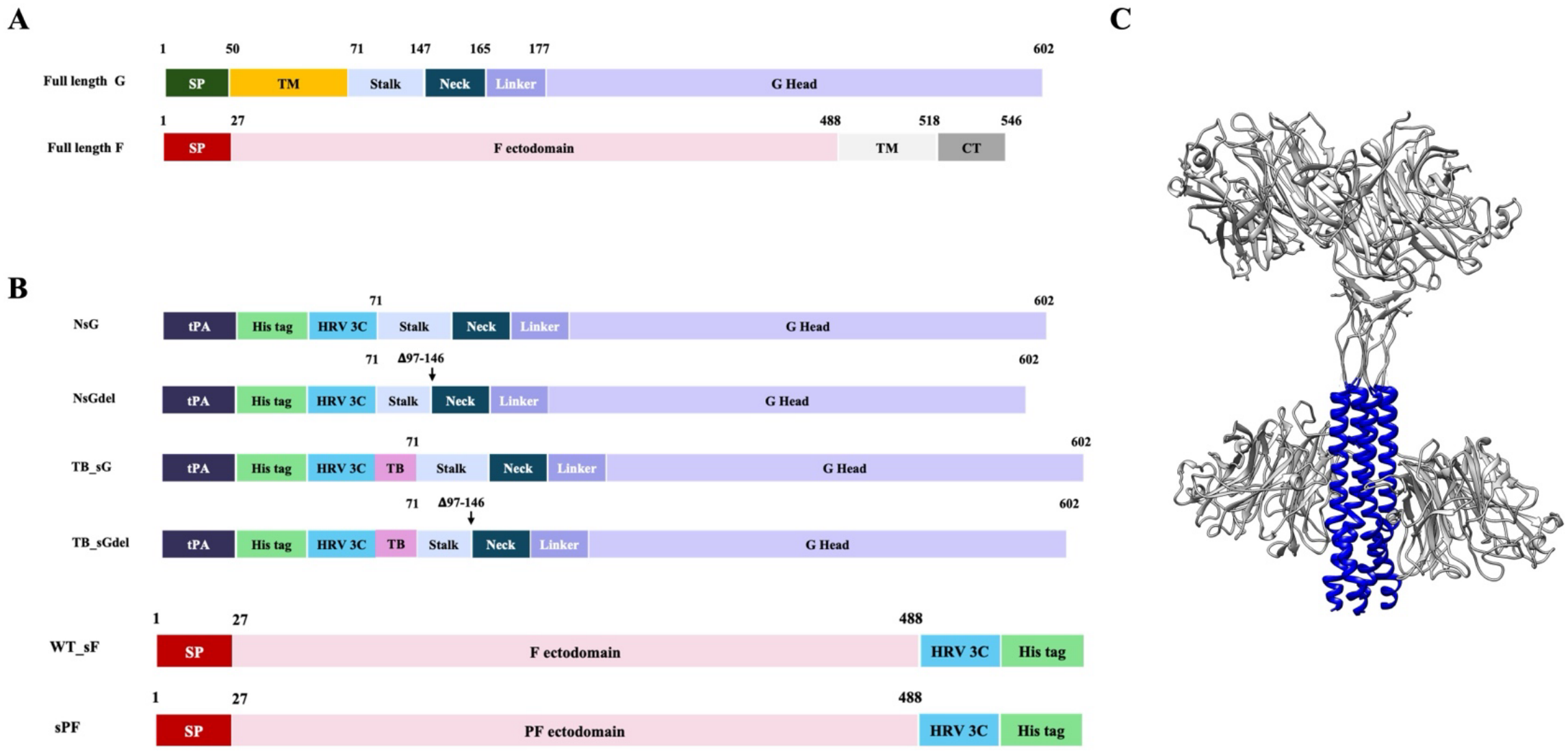
Design of Protein-Based Immunogens (A) Structural and domain architecture of wild-type NiV full length glycoproteins (B) Design of Nipah virus G and F Protein–Based Immunogens for Subunit Vaccines (C) Structure of G protein tetramer made using PDB: 7TXZ, 7TY0. Amino acids 97-146 within the stalk domain are shown in blue.PF ectodomain contains the mutations ( I114C-I104C, L172F and S191P) described previously [20].

The full-length F protein is trimeric on the viral surface and comprises the extracellular region, transmembrane region, and cytoplasmic tail (Fig.1A). To produce the soluble wild type F protein ectodomain (WT-sF), the transmembrane region and the cytoplasmic tail were removed (Fig.1B). As the prefusion conformation elicits the majority of neutralizing antibodies, it is of particular relevance in the vaccine context. Consequently, the F protein ectodomain was stabilized in its prefusion conformation (sPF) by incorporating previously reported stabilizing mutations [20].

### Deletion of residues 97-146 within the stalk domain (NsGdel) markedly enhances protein yield without compromising the thermal stability or folding

The proteins were expressed and purified from Expi293F™ cells (Fig.2A, B and Fig.S2). Among the truncated G protein-based constructs, NsGdel, with truncation of residues 97-146 within the stalk domain, exhibited the highest expression levels and was therefore selected as the head domain-focused G immunogen (Fig.S2). All proteins were purified using Ni-NTA chromatography and showed high purity (Fig.2A, B). Consistent with its expression profile, NsGdel also exhibited the highest recovery following purification among all G protein-based immunogens, including the full-length ectodomain and the tetrameric constructs. This yield is considerably higher than that of the previously reported yield of 2-4 mg/L in 293F cells for G protein constructs [20].The prefusion-stabilized F protein (sPF) was purified at a high yield of 150mg/L. In contrast, WT-sF was recovered at very low levels and was therefore not subjected to further characterization (Fig.2C). The apparent thermal melting temperatures (T_m_) of all down selected immunogens were determined using nano–differential scanning fluorimetry (nano-DSF) (Fig.2D). Neither truncation of the G protein stalk domain nor fusion of the tetramerization domain (tetrabrachion) resulted in a significant change in the thermal stability of the G protein. In contrast, the prefusion-stabilized F protein (sPF) exhibited lower thermal stability compared to the G protein-based immunogens (Table 1). The oligomeric states of the proteins were assessed by size-exclusion chromatography (SEC). Both NsG and NsGdel predominantly existed as monomers (Fig.2E). In contrast, TB_sG formed higher-order oligomers, whereas TB_sGdel surprisingly was primarily monomeric. An examination of the structure does not suggest any reason for this difference as remaining stalk region (residues 71-95) present in NsGdel protein should provide a sufficient linker region for the TB oligomerization to take place. It is possible that because of the conformational entropy of this disordered linker, the TB sequence is unable to tetramerize. In the case of the full-length ectodomain, there is an additional helical stretch from residues 97-146, which may stabilize the tetramer. Since oligomerization can impact immunogenicity [29], for subsequent characterization and immunization studies, NsGdel was selected as the candidate monomeric G protein head domain-focused immunogen due to its highest yield, and predominantly monomeric state as confirmed by Negative stain Electron microscopy (Fig.2F); whereas TB_sG was chosen as the full-length G protein-based oligomeric immunogen. sPF was found to be hexameric in SEC, which was further confirmed by Negative stain Electron microscopy, which revealed a dumbbell-shaped architecture formed by the association of two trimers interacting through their stalk domains (Fig.2E, F). To assess proper folding, NsGdel, TB_sG, and sPF were evaluated for binding to their respective neutralizing antibodies-m102.4 (anti-G), HENV-103 (anti-G), and 4H3 (anti-F), 1H1 (anti-F), 1F5 (anti-F) using biolayer interferometry (BLI) (Fig.2G and Fig.S3). All immunogens exhibited strong binding to their cognate antibodies, with affinities in the nanomolar range. Notably, the oligomeric immunogen TB_sG displayed higher affinity compared to the monomeric NsGdel (Table-2).

**Fig.2:**
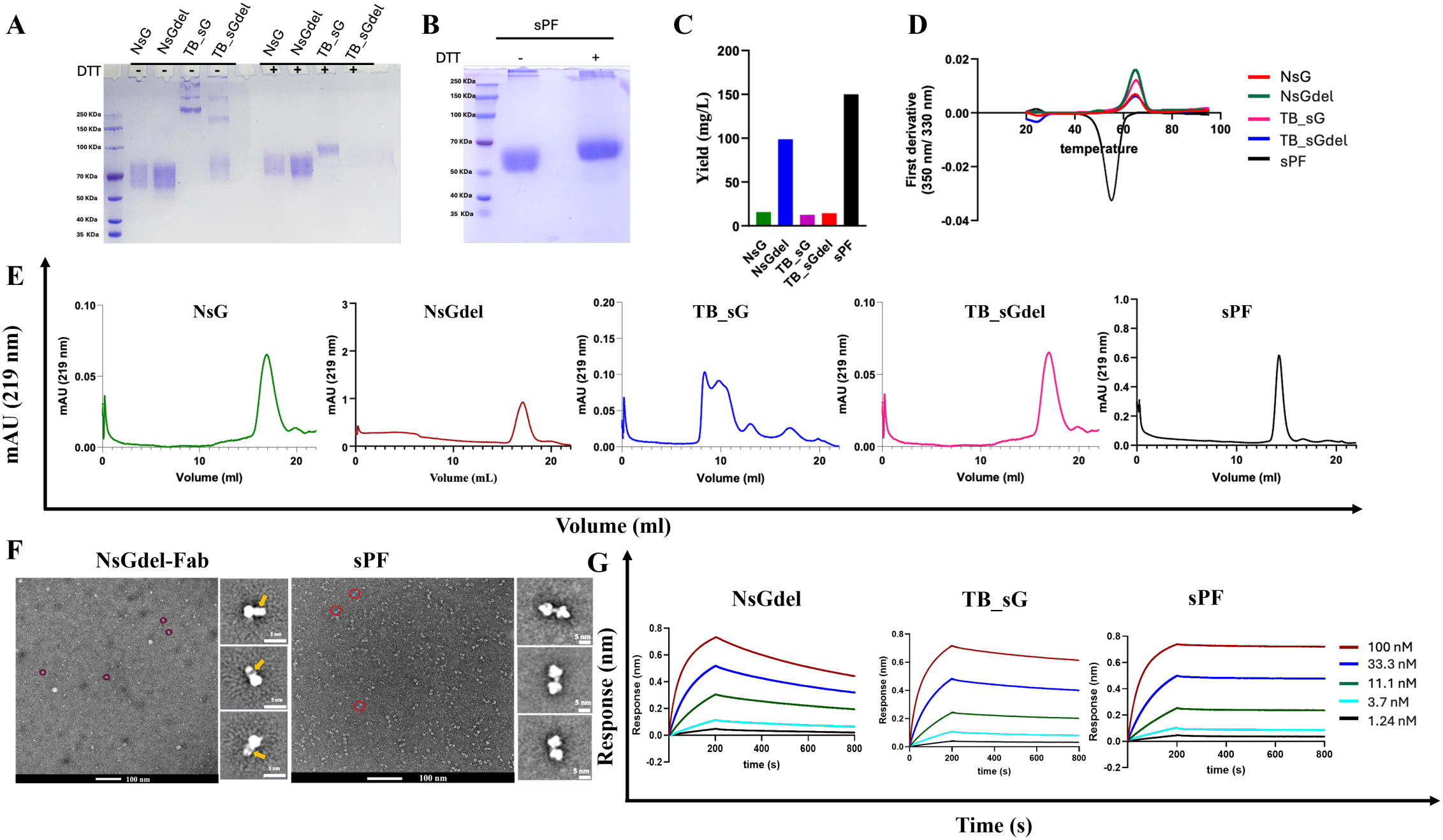
Biophysical characterization of protein-based immunogens (A,B) Non-reducing (left) and reducing (right) SDS–PAGE analysis of G (A) and F (B) protein based immunogens expressed in Expi293F™ cells. (C) Yield of the purified proteins. (D) Thermal denaturation profile of the purified proteins. (E) Size exclusion chromatography profile of the purified proteins. (F) Negative stain EM analysis of NsGdel-m102.4 Fab complex (left) and sPF (right) with insets showing representative 2D class averages.Yellow arrows in the left panel indicate the locations of the Fab domains.(G) BLI binding curves of proteins. NsGdel and TB_sG in PBS (pH 7.4) were assessed for binding with m102.4 (anti-G antibody) and sPF was evaluated for binding with 4H3 (anti-F-antibody).

**Table-1:**
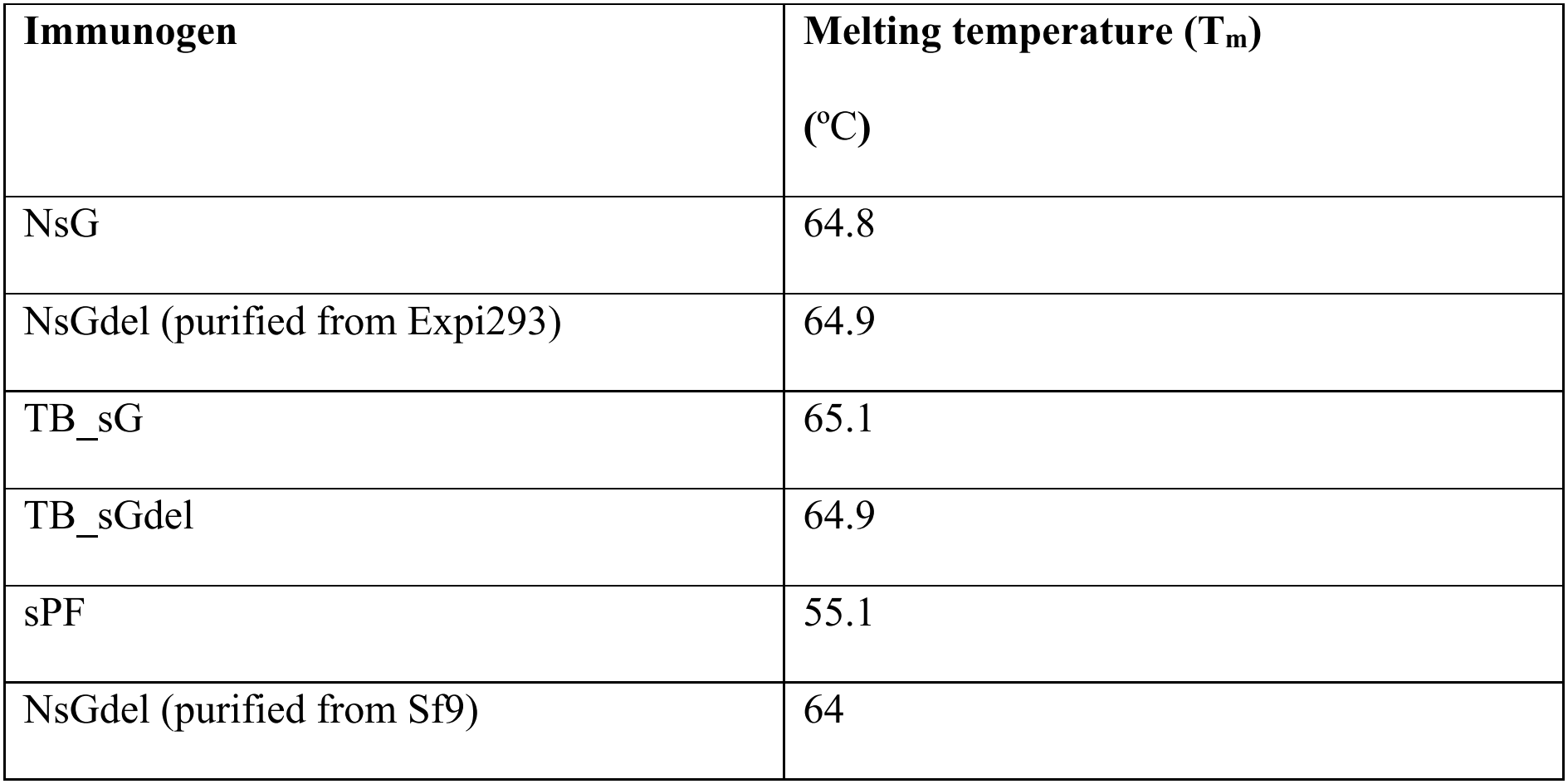
Immunogen thermal stability in PBS buffer.

**Table-2:** Kinetic binding parameters for the immunogens interacting with their respective ligands (antibodies) in PBS (pH 7.4) at 25 °C.

| **Immunogen** | **Ligand** | **k<sub>a</sub> (M<sup>-1</sup> s<sup>-1</sup>)** × 10<sup>5</sup> | **k<sub>d</sub> (s<sup>-1</sup>)** × 10<sup>-4</sup> | **K<sub>D</sub> (nM)** | ***R*<sup>2</sup>** |
|---|---|---|---|---|---|
| NsGdel | m102.4 | 2.0 ± 0.004 | 8.4 ± 0.01 | 4.4 ± 0.01 | 0.99 |
| TB_sG | m102.4 | 1.8 ± 0.004 | 2.7 ± 0.01 | 1.5 ± 0.007 | 0.99 |
| sPF | 4H3 | 1.5 ± 0.004 | 0.4 ± 0.01 | 0.2 ± 0.008 | 0.99 |
| NsGdel | HENV 103 | 3.9 ± 0.02 | 2.2 ± 0.02 | 0.6 ± 0.008 | 0.99 |
| TB_sG | HENV 103 | 6.3 ± 0.1 | 16.2 ± 0.1 | 2.6 ± 0.008 | 0.96 |
| sPF | 1F5 | 0.2 ± 0.01 | 0.4 ± 0.2 | 1.7 ± 0.7 | 0.92 |
| sPF | 1H1 | 0.5 ± 0.006 | 4.4 ± 0.06 | 9.1 ± 0.2 | 0.99 |
| NsGdel (Sf9) | m102.4 | 3.96± 0.008 | 13.3± 0.09 | 3.36± 0.07 | 0.96 |

### All protein immunogens withstand transient thermal stress at 50 °C for 1 hour while retaining antigenicity

Tolerance to transient thermal stress is a desirable attribute for vaccines, particularly in low and middle-income countries where cold-chain infrastructure is limited. All immunogens were incubated in 1XPBS (pH-7.4) at temperatures ranging from 4 to 75 °C for 1 hour, followed by cooling to room temperature. Their structural integrity and antigenicity were subsequently evaluated using nanoDSF and biolayer interferometry (BLI), respectively (Fig.3 and Fig.S4). All tested immunogens could withstand transient thermal stress at 50 °C for 1 hour without losing their structural integrity (Fig.3A) and retained binding to their cognate antibodies (Fig.3B and Fig.S4). Incubation of the immunogens at their respective apparent melting temperatures (T_m_) for 1 hour, resulted in loss of proper folding and antigenicity, which was further exacerbated upon exposure to higher temperatures, such as 75 °C (Fig.3).

**Fig.3:**
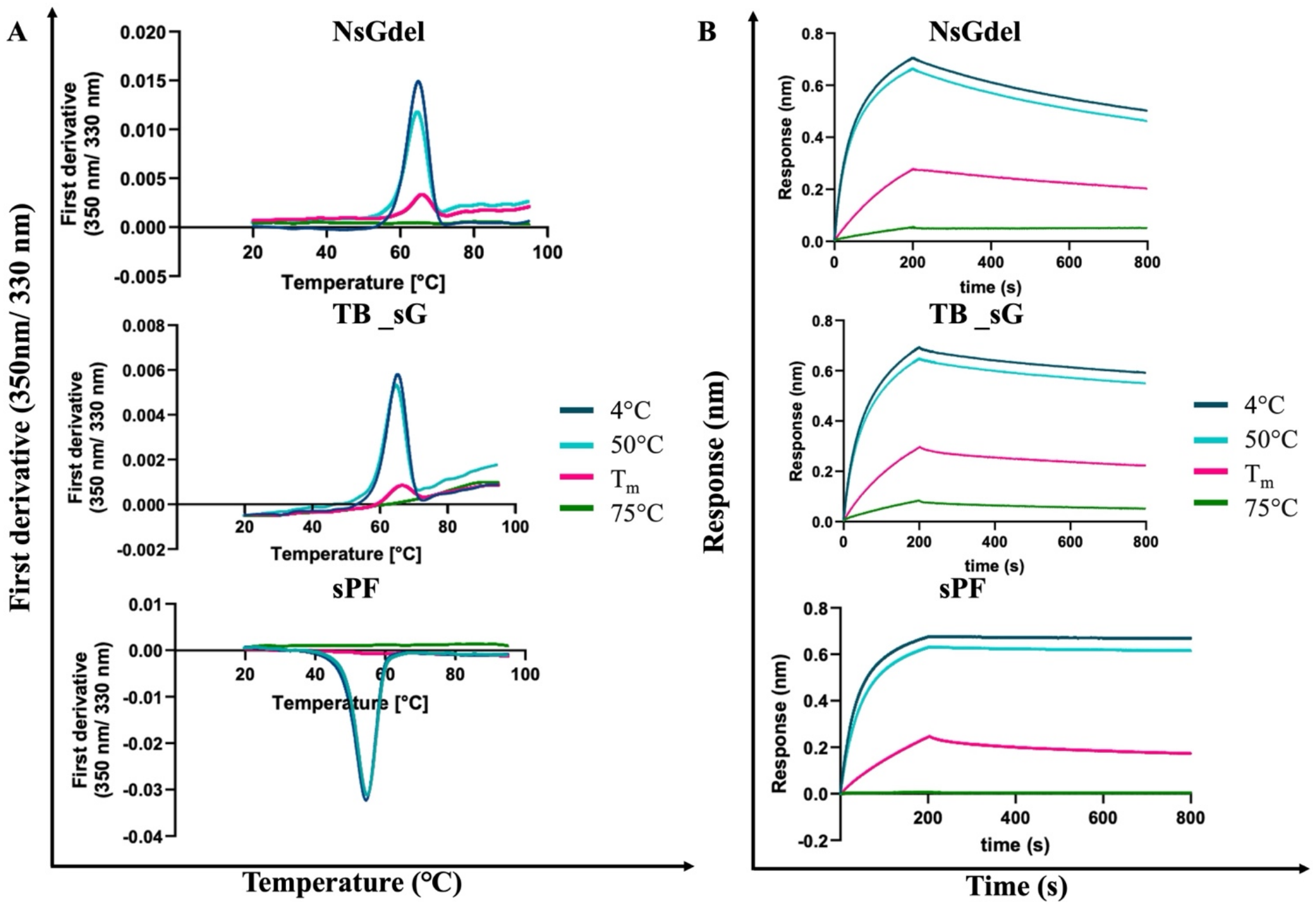
Thermal tolerance of the purified proteins after one hour incubation in 1x PBS at the indicated temperatures followed by cooling back to 20°C (A) NanoDSF profiles. (B) Biolayer interferometry (BLI) binding curves to conformation specific antibodies (with m102.4 for G protein based immunogens and with 4H3 for F protein based immunogens)

### Design, synthesis, and characterization of mRNA-LNP-based immunogens

A panel of mRNA-based immunogens was designed to mirror the selected protein-based constructs. mRNA-G encodes the membrane-anchored full-length wild-type G protein, whereas mRNA-Gdel encodes the membrane-anchored Gdel variant. For the F protein, mRNA-F and mRNA-PF constructs were generated to express membrane-anchored wild-type and prefusion-stabilized F proteins, respectively. In both F constructs, the cytoplasmic tail (33 amino acids at the C-terminus) was truncated, consistent with previous reports, this results in enhanced pseudovirus titers [30]; in our study, this modification also improved cell surface expression. An mRNA construct encoding a soluble chimeric PF-G fusion protein (mRNA PF-G) was included as a reference, as this design is currently under clinical development by Moderna (Fig.4A). All mRNAs were *in vitro* transcribed, purified (Fig.4B), and evaluated for *in vitro* expression. The mRNA Gdel showed higher cell surface expression than mRNA G when probed with m102.4 antibody. As expected, the *in vitro* expression of mRNA PF was higher than mRNA WT-F when equal amounts of mRNA were transfected, and the expression was probed with 4H3, a prefusion conformation-specific antibody (Fig.4C, D). The mRNAs were encapsulated in lipid nanoparticles (LNPs), and dynamic light scattering (DLS) analysis demonstrated that the resulting mRNA–LNP formulations were monodisperse, with particle sizes <100 nm and a polydispersity index (PDI) <0.2 (Fig.4E,F). The integrity of the encapsulated mRNA within the LNPs was confirmed to be preserved, as assessed by agarose gel electrophoresis (Fig.4G). The encapsulation efficiency of the mRNA-LNP formulations was determined to be >90% (Fig. 4H).

**Fig.4:**
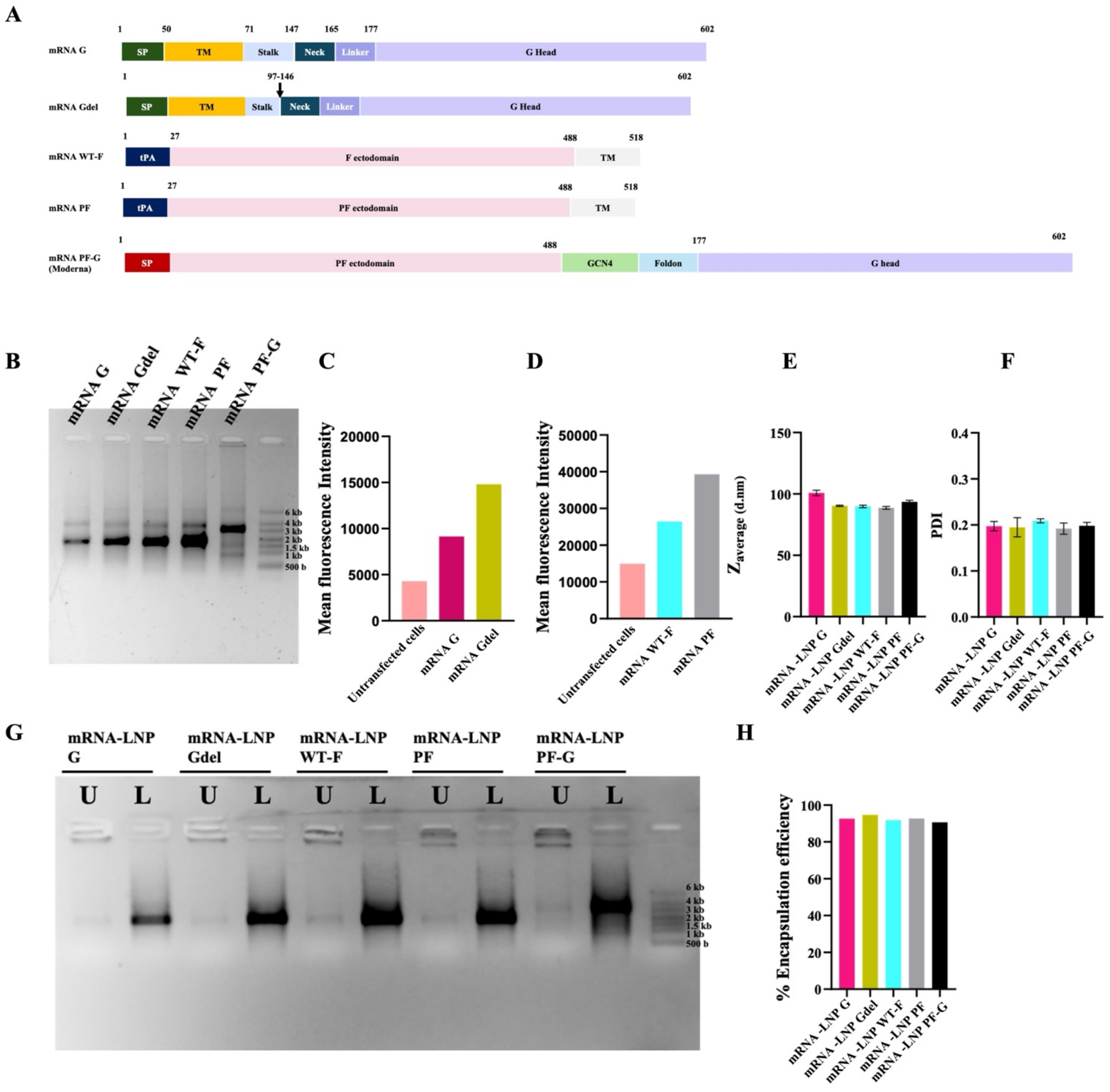
mRNA-LNP design and characterization. (A) Schematic representation of mRNA constructs encoding G or F protein-based immunogens. All G protein-based constructs contained the native NiV G signal peptide (SP) and transmembrane (TM) domain. In contrast, F protein-based constructs were designed with a tissue plasminogen activator (tPA) signal peptide to enhance secretion while retaining the native TM domain of the NiV F protein. The mRNA PF-G (Moderna) construct encodes a secreted chimeric protein consisting of the prefusion-stabilized F protein fused to the NiV G head domain. (B) Agarose gel electrophoresis of purified mRNAs. (C, D) Flow cytometry-based assessment of *in vitro* expression of mRNA constructs encoding G (C) and F (D) proteins at 24 h post-transfection. (E, F) Dynamic light scattering (DLS) analysis of mRNA-LNPs showing particle size distribution (E) and polydispersity index (F). (G) Agarose gel electrophoresis of mRNA-LNPs to assess integrity of encapsulated mRNA, where U denotes unlysed and L denotes lysed samples. (H) Quantification of mRNA encapsulation efficiency by densitometric analysis of the gel bands shown in Fig. G.

### After a single immunization, the subunit protein vaccines are more immunogenic than the corresponding mRNA-LNP formulations

The immunogenicity of all the protein or mRNA-LNP-based immunogens was evaluated in the C57BL/6 mice model. Animals received two immunizations administered 21 days apart (Fig.5A). Mice either received 10 μg of adjuvanted protein formulation or 10 μg of mRNA-LNPs. To assess the importance of incorporating both G and F proteins in the vaccine formulations, two cocktail groups were included in which mice received total 20 μg of adjuvanted NsGdel and sPF proteins (10 μg each) or 20 μg of mRNA-LNP Gdel and mRNA-LNP PF (10 μg each). As a reference group, mRNA-LNP PF-G was included in the study (Fig.5B). Two weeks post-prime immunization, the sera were evaluated for binding against G protein ectodomain or prefusion stabilized F protein using ELISA. Following prime immunization, the mRNA-LNP groups exhibited comparatively lower antibody titers than the corresponding adjuvanted protein groups (Fig.S5A,B). While the individual G protein-based formulations (NsGdel, TB_sG, mRNA-LNP G and mRNA-LNP Gdel) elicited higher anti-G antibody titers than the reference mRNA-LNP PF-G group, the anti-F antibody titers elicited by the F protein-based immunogens were either comparable (sPF) or lower (mRNA-LNP WT-F and mRNA-LNP PF) than the reference mRNA-LNP PF-G group. The cocktail groups (sPF + NsGdel and mRNA-LNP PF + Gdel) elicited antigen-specific antibody responses comparable to those observed with the respective individual immunogens. 14 days following boost immunization, both the adjuvanted protein formulations and their corresponding mRNA-LNPs elicited comparable antibody titers. All individual G protein-based and cocktail immunogens elicited higher anti-G antibody titers compared to the reference mRNA-LNP PF-G group, although not reaching statistical significance (Fig. S5C). Following the boost, anti-F antibody titers were comparable across all groups containing F immunogens, except for mRNA-LNP WT-F, which elicited significantly lower titers, indicating that the WT-F protein induces a reduced level of prefusion conformation-specific antibodies. Notably, the mRNA cocktail group exhibited a modestly lower anti-F antibody response compared to the individual stabilized F protein-based immunogens (Fig.S5D). Durable humoral immune responses were observed, as all vaccinated mice maintained high anti-G and anti-F antibody titers 8 months after boost immunization (Fig. S5E-F).

**Fig.5:**
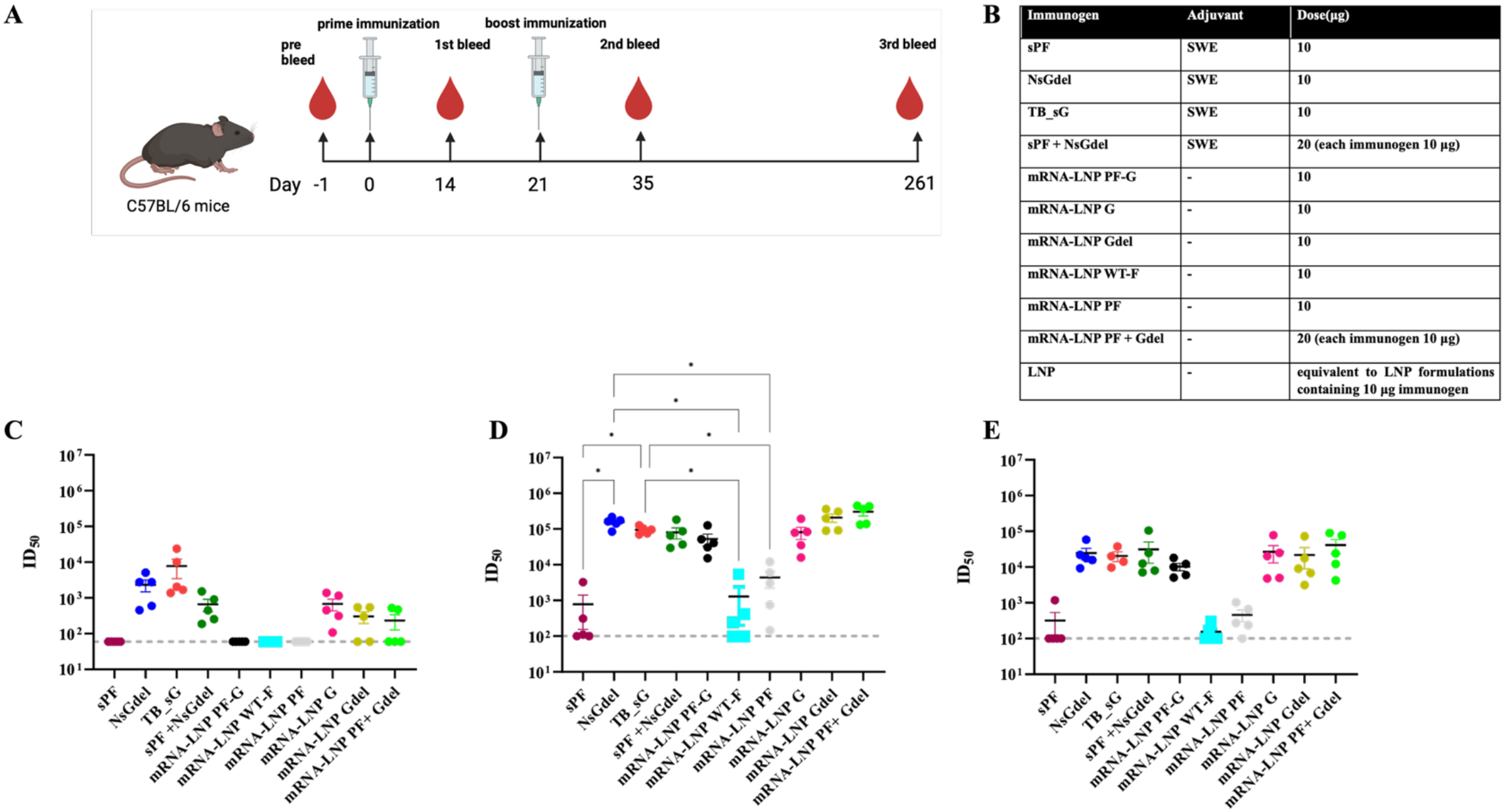
Immunogenicity in Mice. (A) Schematic of the prime-boost immunization regime. (B) Immunogen composition and dosing. (C-E) Homologous pseudoviral neutralization titers against NiV-Malaysia 1998 strain for individual groups following 14 days post prime (C), 14 days post boost (D), and 240 days post boost (E) immunizations. The dotted line indicates the assay’s limit of detection (LOD). Sera from mice immunized with LNP alone had titers below the LOD.

### G protein elicits substantially higher and more durable cross-neutralizing antibody responses against recently circulating NiV strains than F protein

Sera collected from mice after immunization were evaluated for neutralizing activity against the homologous NiV-Malaysia 1998 pseudovirus. Post-prime immunization, none of the F protein-only immunogens or the reference mRNA-LNP PF-G vaccine elicited detectable neutralizing antibody titers. In contrast, G protein-based immunogens induced measurable neutralizing responses, with the adjuvanted protein vaccines exhibiting higher neutralization titers than their corresponding mRNA-LNP formulations, consistent with the antigen-specific IgG endpoint titers observed by ELISA. Notably, despite containing an equivalent dose of the G protein immunogen, the cocktail vaccine groups elicited lower neutralization titers than the corresponding G protein-only vaccine groups. Thus, inclusion of the F protein did not enhance the neutralization potency of both the reference mRNA-LNP PF-G vaccine and the cocktail vaccine formulations (Fig. 5C). Following boost immunization, F protein-based immunogens continued to elicit significantly lower neutralizing antibody titers than G protein-based immunogens (Fig.5B). mRNA-LNP WT-F elicited lower pseudoviral neutralization titers than mRNA-LNP PF, consistent with the binding antibody titers measured by ELISA (Fig.5D and S3D). Among the G protein-derived immunogens, the stalk-truncated construct elicited the highest neutralization titers both as an adjuvanted protein (NsGdel) and as an mRNA-LNP formulation (mRNA-LNP Gdel). Notably, the pseudoviral neutralization titers of the cocktail groups were not higher than those of the G protein-only immunogens, confirming that the G protein alone accounts for the majority of the neutralizing antibody response. The overall neutralization profile was largely maintained 8 months after booster immunization, with only a modest 2- to 10-fold decline in neutralizing antibody titers (Fig. 5E). Importantly, vaccine formulations containing the G protein alone consistently elicited higher pseudoviral neutralization titers against the homologous NiV-Malaysia 1998 strain than the reference mRNA-LNP PF-G vaccine throughout the study period (Fig. 5C-E). Similar trends were observed for neutralization against recent Nipah virus strains, including the Nipah virus Kerala 2023 strain (GenBank: OR820507.1) and the Nipah virus Bangladesh 2025 strain (GenBank: PX130164.1) (Fig.6 A-D), indicating G protein elicits more durable cross-neutralizing antibody responses against recent heterologous NiV strains than the F protein. Sera from mice immunized with G-based immunogens also exhibited substantial competition with EphrinB2-Fc (61–92% at 1:15 dilution), suggesting that a considerable proportion of the antibody response targets or sterically interferes with the receptor-binding site of G protein (Fig. S6).

**Fig.6:**
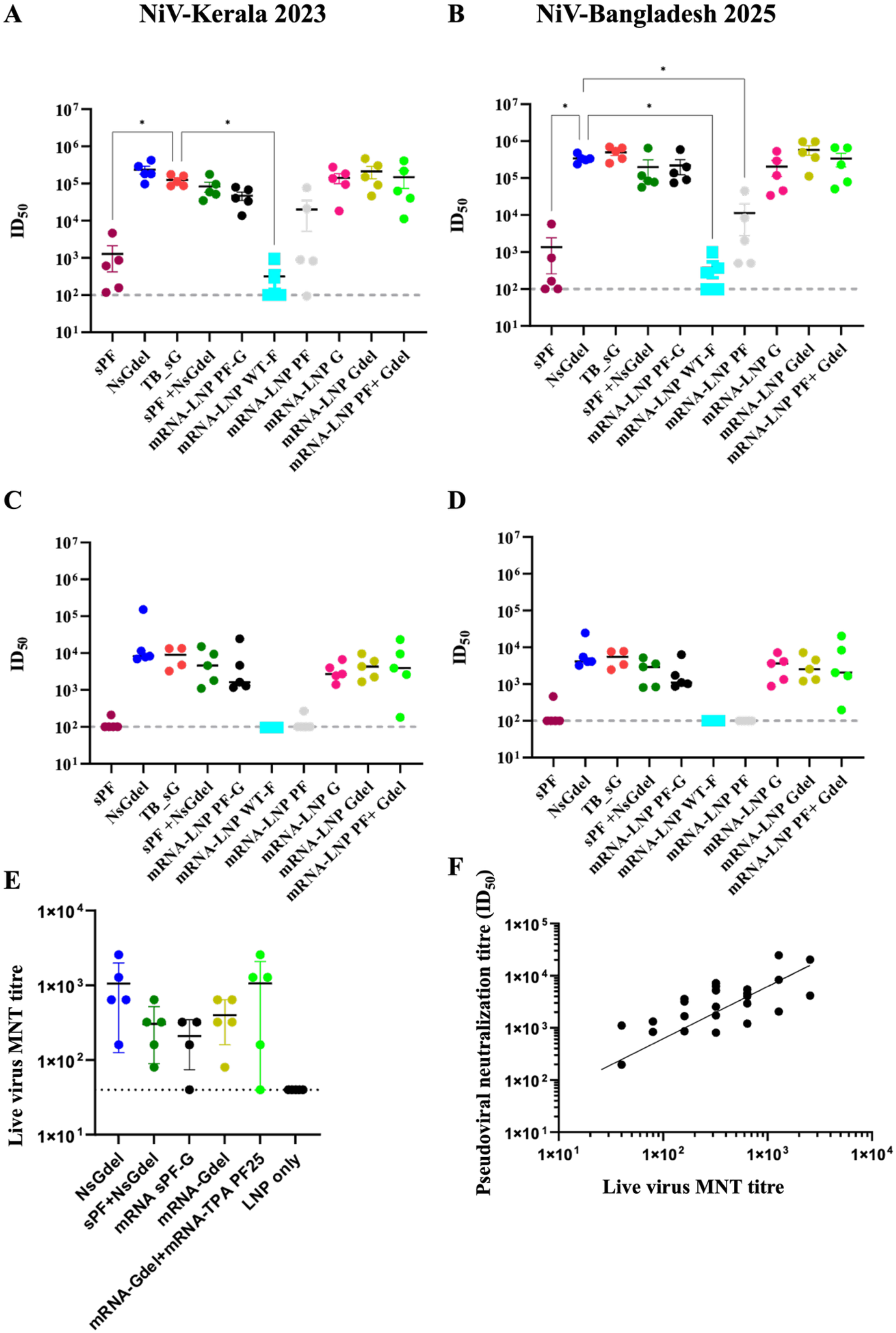
Heterologous pseudoviral and live-virus neutralization titers. (A-D) Sera collected 14 days (A, B) and 240 days (C, D) after the booster immunization were assessed for neutralizing activity against the NiV-Kerala 2023 (A, C) and NiV-Bangladesh 2025 (B, D) pseudoviruses. (E) Live-virus neutralization activity of sera collected 240 days after the booster immunization was evaluated against the Indian NiV isolate (NIV 1854542) using a microneutralization test (MNT). (F) Correlation between pseudoviral neutralization titers (ID₅₀) and live-virus MNT titers. The dotted line indicates the limit of detection (LOD). Sera from mice immunized with LNP alone had titers below the LOD.

### G-based immunogens elicited durable live-virus neutralizing responses, with no clear additional benefit from incorporating F-based immunogens

To further assess the contribution of F-based immunogens to neutralizing activity, sera collected 240 days after the booster immunization were evaluated against the Indian NiV isolate (NIV 1854542) using a microneutralization test (MNT). Consistent with the pseudoviral neutralization results, the MNT titers elicited by the stalk-truncated G protein immunogen (NsGdel) and its mRNA-LNP counterpart (Gdel) were comparable to those induced by formulations containing additional F-based immunogens. These findings indicate that incorporating F-based immunogens did not provide a discernible advantage in live-virus neutralization (Fig. 6E). Furthermore, pseudoviral neutralization titers were approximately 6.2-fold higher than the corresponding live-virus MNT titers (Fig. 6F). When using this correction for the pseudoviral titers in the boost sera, it indicates that these have live virus neutralization titers of ∼150,000. This is well in excess of the protective neutralization titers of <1:50 inferred from hamster [22] as well NHP [7] challenge studies.

### Both protein- and mRNA-LNP-based immunogens elicited broadly comparable cellular immune responses with limited additional benefit from incorporating F-based immunogens

Cellular immunity is an important component of antiviral vaccine-induced protection and can complement humoral immune responses. To characterize the T-cell responses elicited by the protein- and mRNA-LNP-based immunogens, 6-week-old C57BL/6 mice received two immunizations administered 14 days apart. Spleens were collected 12 days after the booster dose, and isolated splenocytes were stimulated with overlapping 15-mer peptide pools spanning the NiV G or F protein sequences. Stimulation with either peptide pool elicited predominantly Th1-associated cytokine responses in CD4+ and CD8+ T-cell populations (Fig. 7). Compared with the PBS control group, vaccinated animals generally exhibited higher frequencies of IL-2- and IFN-γ-producing CD4+ and CD8+ T cells, although statistical significance was observed only in selected groups (Fig. 7A, B, E, F, J, N).

**Fig.7:**
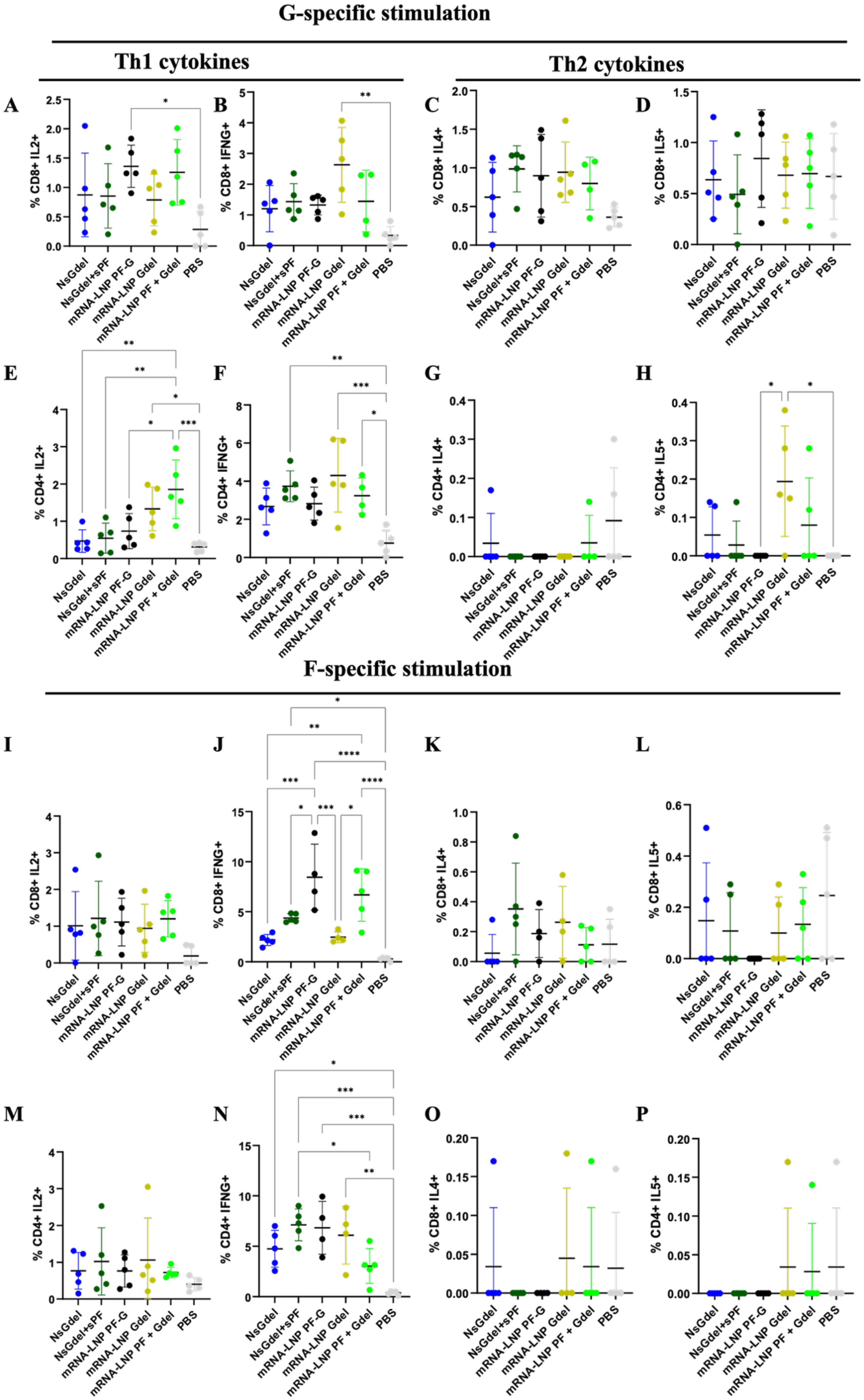
T cell immunogenicity. (A–P) Splenocytes isolated from immunized mice were stimulated with G-specific (A–H) or F-specific (I–P) peptide pools to assess intracellular cytokine production by CD8+ (A–D, I–L) and CD4+ (E–H, M–P) T cells. Th1-associated cytokine responses were assessed by measuring IL-2-producing (A, E, I, M) and IFN-γ-producing (B, F, J, N) T cells, whereas Th2-associated responses were evaluated by measuring IL-4-producing (C, G, K, O) and IL-5-producing (D, H, L, P) T cells.

Overall, cellular responses were broadly comparable between the mRNA-LNP and corresponding SWE-adjuvanted protein immunogens, with significant differences limited to two subsets: the protein cocktail elicited higher frequencies of F-specific CD4+IFN-γ+ T cells (Fig. 7N), whereas the mRNA-LNP cocktail induced higher frequencies of G-specific CD4+IL-2+ T cells (Fig. 7E). Notably, the Gdel-encoding mRNA-LNP also showed qualitatively higher frequencies of G-specific CD4+IL-2+, CD4+IFN-γ+, CD8+IFN-γ+, and CD4+IL-5+ T cells than its protein counterpart (Fig. 7B, E, F, H). Similarly, the mRNA-LNP cocktail showed qualitatively higher F-specific CD8+IFN-γ+ responses than the protein cocktail (Fig. 7J).

Interestingly, stimulation with F-derived peptides also elicited T-cell responses in mice immunized exclusively with G-based immunogens, suggesting possible cross-reactivity or cross-activation of T cells (Fig. 7I-P). Apart from the differences observed in F-specific CD8+IFN-γ+ (Fig.7J) responses, the inclusion of F-based immunogens did not confer a consistent additional advantage in the T-cell responses measured in this study.

### The stalk-truncated G protein construct exhibits high thermostability both as mRNA-LNP and protein formulations

To investigate the effect of mRNA length on the thermostability of mRNA-LNP formulations, two vaccines encapsulating either the shorter mRNA Gdel or the longer mRNA PF-G were selected for analysis. Formulations were stored at either 4 °C or 25 °C for up to 16 days, and their physicochemical stability was assessed by dynamic light scattering (DLS). Particle size and polydispersity index (PDI) remained largely unchanged at both temperatures, although a slight increase in PDI was observed for the longer mRNA-LNP PF-G formulation stored at 25 °C (Fig. 8A-D). The integrity of the encapsulated mRNA was subsequently evaluated by agarose gel electrophoresis following LNP lysis (Fig. 8E, F). After 16 days of storage at 25 °C, the shorter Gdel mRNA-LNP formulation retained a higher proportion of intact mRNA relative to storage at 4 °C (Fig. 8G), suggesting that shorter mRNA transcripts may be less susceptible to hydrolytic degradation within LNP formulations.

**Fig.8:**
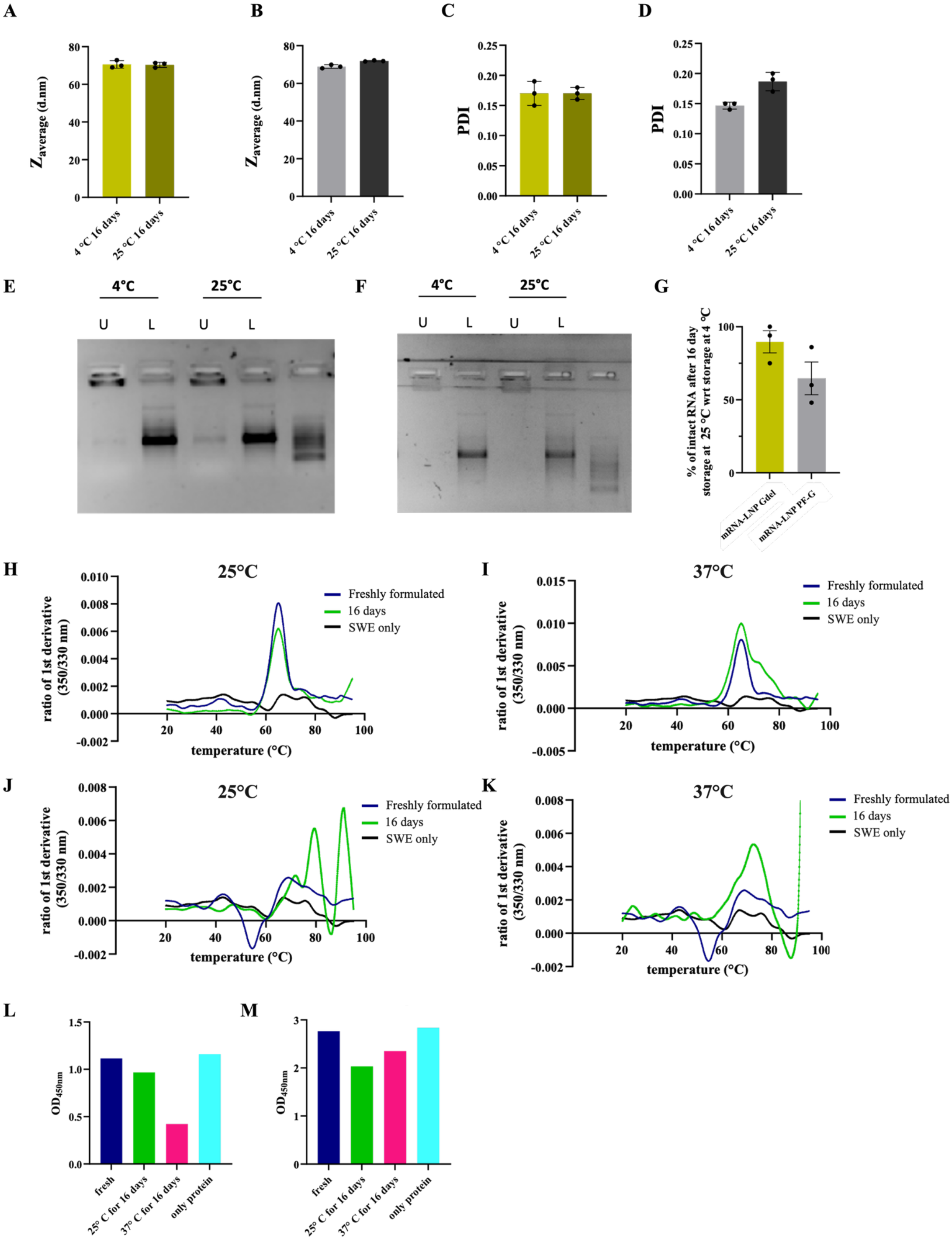
Thermostability of vaccine formulations. (A-G) mRNA-LNPs were stored at indicated temperatures for 16 days.(A-D) Dynamic light scattering (DLS) analysis of stored mRNA-LNP Gdel (A,C) and mRNA-LNP PF-G (B,D) showing particle size distribution (A,B) and polydispersity index (C,D). (E,F) Agarose gel electrophoresis of stored mRNA-LNP Gdel (E) and mRNA-LNP PF-G (F) to assess integrity of encapsulated mRNAs after storage, where U denotes unlysed and L denotes lysed samples. (G) Percentage of intact encapsulated mRNA retained after 16 days of storage at 25°C w.r.t storage at 4°C. (H-K) Protein formulations containing SWE were stored at indicated temperatures for 16 days. NanoDSF profiles of freshly formulated and stored adjuvanted NsGdel proteins (H,I) and sPF proteins (J,K) at 25°C (H,J) and 37°C (I,K). The antigenicity of freshly formulated and stored adjuvanted NsGdel (L) and sPF (M) proteins was assessed by ELISA based on their binding to the conformation specific monoclonal antibodies m102.4 and 1F3, respectively.

To evaluate the thermostability of the protein vaccine formulations, SWE-adjuvanted NsGdel and sPF proteins were stored at either 25 °C or 37 °C for up to 16 days. Structural stability and antigenicity were subsequently assessed by nano-differential scanning fluorimetry (DSF) and ELISA, respectively. NanoDSF analysis demonstrated that the NsGdel formulation remained structurally stable for at least 16 days at 25 °C (Fig.8H). In contrast, storage at 37 °C resulted in the appearance of a shoulder in the thermal unfolding profile, indicative of protein aggregation (Fig.8I). Consistent with these findings, ELISA revealed reduced antigenicity of the NsGdel formulation following storage at 37 °C compared with that stored at 25 °C (Fig.8J), indicating partial loss of conformational integrity at the higher storage temperature. In contrast, nanoDSF analysis of the sPF formulation revealed evidence of protein aggregation following 16 days of storage at both 25 °C and 37 °C (Fig.8K, L). Interestingly, despite these structural changes, the antigenicity of the sPF formulation was largely preserved under both storage conditions, as determined by ELISA (Fig.8M). Overall, the stalk-truncated NiV G protein vaccine demonstrated high thermostability in both mRNA-LNP and adjuvanted protein formulations, maintaining structural integrity after 16 days of storage at 25 °C.

### Sf9-derived NsGdel retains comparable antigenicity and thermostability to Expi293-derived protein

In addition to mammalian cells, we also evaluated the yield and antigenicity of NsGdel from insect cells. NsGdel purified from mammalian (Expi293) and insect (Sf9) cells was analyzed by SDS–PAGE. The Expi293-derived protein exhibited a diffuse band compared with the sharper band observed for the Sf9-derived protein, potentially reflecting differences in glycosylation patterns between the two expression systems (Fig. 9A). The antigenicity of Sf9-purified NsGdel was assessed by BLI using m102.4, demonstrating comparable binding affinity (K_D_ = 3.36 nM) (Fig. 9B) to that of the Expi293-derived protein. The thermostability of both proteins was assessed by nanoDSF, revealing comparable melting temperatures (Tm of Sf9 purified protein-64°C and Tm of Expi purified protein-64.9°C) (Fig. 9C).

**Fig.9:**
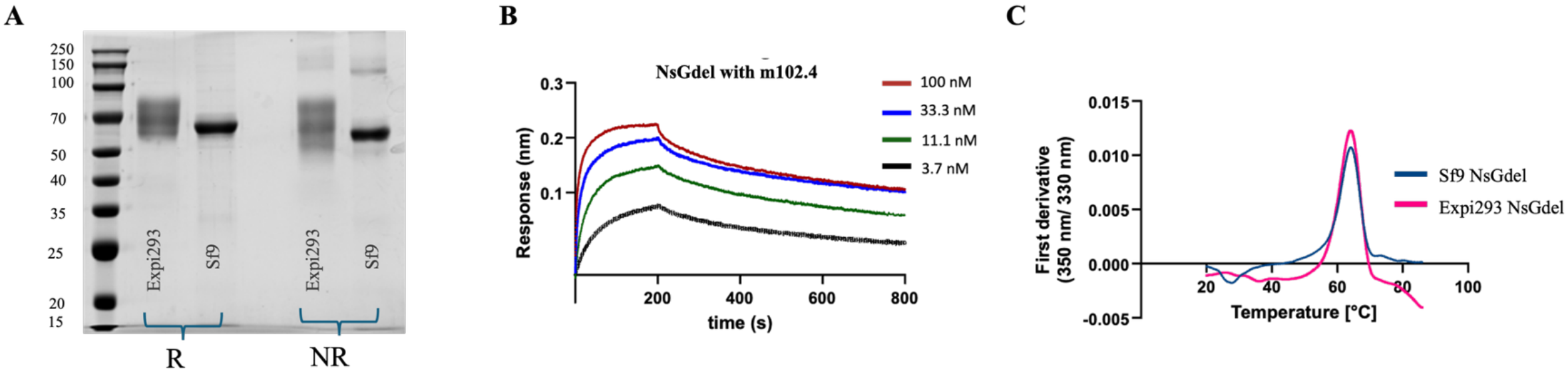
Expression and characterization of NsGdel Produced in Sf9 Insect Cells. (A) NsGdel expressed and purified from mammalian (Expi293) and insect (Sf9) cells was analyzed by SDS–PAGE under reducing (R) and non-reducing (NR) conditions.(B) BLI binding curves showing the binding of Sf9-purified NsGdel with the anti-G antibody m102.4 in PBS (pH 7.4).(C) Thermal denaturation profile of NsGdel proteins purified from mammalian (Expi293) and insect (Sf9) cells.

## Discussion

Despite being a WHO- and CEPI-prioritized pathogen, NiV remains a significant epidemic threat due to its high case fatality rate, human-to-human transmission, and widespread bat reservoirs. Sporadic outbreaks and limited commercial demand also constrain industry investment in vaccine development and manufacturing. Nevertheless, recent advances in vaccine technologies offer renewed opportunities for NiV prevention.

In this study, we evaluated protein subunit and mRNA-LNP platforms for developing NiV vaccine candidates, leveraging the established safety profile of protein vaccines and the design flexibility and scalability of mRNA-LNP technology. Although no NiV vaccine is currently approved, several candidates are in clinical development, targeting G alone or both G and F proteins. These include the HeV-G-based subunit vaccine HeV-sG-V (NCT04199169), the G-expressing rVSV vaccine PHV02 (NCT05178901; NCT06221813), the PreF/G-encoding mRNA-LNP vaccine mRNA-1215 (NCT05398796), and the adenovirus-vectored vaccine ChAdOx1-NipahB (ISRCTN87634044). Amongst them, the only subunit protein vaccine candidate is based on Hendra virus G (HeV-G) protein sequence, which has a substantial sequence divergence from NiV G proteins (∼78.7% identity). To delineate the contributions of individual immunogens, in this study a panel of G and F protein-based constructs was generated and evaluated for immunogenicity in a mouse model. Notably, deletion of residues 97-146 within the G protein stalk domain (NsGdel) markedly increased protein yield without adversely affecting thermal stability or structural integrity (Fig.1B, 2,3). Consistently, the corresponding mRNA construct (mRNA-Gdel) also demonstrated enhanced *in vitro* expression (Fig.4C). Despite eliciting significantly lower antibody titers following the prime immunization, mRNA-LNP vaccines achieved long-term antibody responses comparable to those induced by the corresponding adjuvanted protein vaccines after booster immunization. All tested immunogens induced comparable or modestly higher antibody titers relative to the reference mRNA-LNP PF-G construct, with the exception of mRNA WT-F, which exhibited reduced responses, underscoring the importance of prefusion stabilization of the F protein. The observation that cocktail immunogens elicited antibody titers comparable to those induced by their respective individual immunogens suggests that co-administration of both antigens does not significantly influence their individual immunogenicity (Fig.S3).

Although viral challenge studies provide the most direct assessment of NiV vaccine efficacy, their implementation is restricted by the requirement for BSL-4 facilities. Alternative assays and reliable correlates of protection (CoPs)-measurable immune parameters predictive of protection without pathogen exposure-are therefore essential for vaccine evaluation.[31–34]. Both humoral and cellular immune responses are considered important for protection against Nipah virus infection [35,36]. Neutralizing antibodies are one of the primary correlates of protection, as demonstrated across multiple animal models and supported by limited data from human infections during past outbreaks [7,37–39].Previous studies have reported comparable pseudoviral neutralization titers in BALB/c mice immunized with mRNA encoding soluble WT-F or soluble G protein [23]. In contrast, our results showed that a single immunization of C57BL/6 mice with G-based immunogens elicited significantly higher neutralizing antibody responses than F-based immunogens or the reference PF-G mRNA-LNP vaccine, with no added benefit from incorporating F (Fig. 5C). Against recently circulating NiV strains, G-based immunogens elicited pseudoviral neutralization titers that were comparable to or modestly higher than those induced by the reference PF-G mRNA-LNP and cocktail formulations (Fig. 6). Additionally, comparative sequence alignments of the G and F proteins from the NiV isolates evaluated in this study have been included in (Fig. S7 and S8), respectively, to illustrate their sequence conservation and amino acid variations. These analyses provide further context for interpreting the observed cross-neutralization among the tested isolates. In agreement with these findings, the inclusion of additional F-based immunogens did not confer a discernible advantage in live-virus neutralization against the heterologous Indian NiV isolate (Fig. 6E). Notably, the live-virus microneutralization titres elicited by the G protein-containing formulations substantially exceeded previously reported protective titres in hamster and nonhuman primate (NHP) challenge studies [7,22]. Although direct comparisons are limited by differences in vaccine dose and animal models, the comparable or superior neutralization responses relative to the Moderna-like PF-G comparator support the potential of these formulations to confer protection, as demonstrated for the comparator in NHPs [40]. Furthermore, pseudovirus neutralization titres were approximately 6.2-fold higher than the corresponding live-virus MNT titres (Fig. 6F). Applying this correction to the post-boost pseudovirus titres yields estimated live-virus neutralization titres of approximately 1:150,000, substantially exceeding the protective titres (below 1:50) inferred from hamster [22] and NHP [7] challenge studies. Our G-based immunogens also elicited substantial EphrinB2-Fc competition (86-92%) versus 61% for the mRNA-LNP preF-G formulation at a 1:15 dilution of the sera, indicating that a considerable fraction of serum antibodies interfered with receptor binding to G protein (Fig. S6). Since NiV and HeV share the ephrin-B2 and ephrin-B3 receptors, RBS-targeting antibodies have shown the potential to mediate cross-neutralization against HeV [41,42]. Thus, the substantial RBS-blocking activity observed in our study raises the possibility of broader protection against HeV, which requires further investigation. Unfortunately, we were not successful in making pseudoviral constructs for HeV despite making multiple attempts using both full-length and cytoplasmic tail-deleted versions of the HeV F and G proteins.

Cell-mediated immune responses complement antibody-mediated immunity and play a crucial role in antiviral immunity. Overall, cellular responses were broadly comparable between the mRNA-LNP and corresponding SWE-adjuvanted protein immunogens, with significant differences observed in only two subsets: the protein cocktail elicited higher frequencies of F-specific CD4+IFN-γ+ T cells (Fig. 7N), whereas the mRNA-LNP cocktail induced higher frequencies of G-specific CD4+IL-2+ T cells (Fig. 7E). Interestingly, stimulation with F-derived peptides also elicited T-cell responses in mice immunized exclusively with G-based immunogens, suggesting possible cross-reactivity or cross-activation of T cells (Fig. 7I-P). Apart from the differences observed in F-specific CD8+IFN-γ+ (Fig.7J) responses, the inclusion of F-based immunogens did not confer a consistent additional advantage in the T-cell responses measured in this study. Furthermore, oligomerization of G did not result in any significant enhancement in immunogenicity (Fig.5 C-D and Fig.6). Additionally, the G protein constructs were highly thermotolerant, retaining their antigenicity following transient exposure to 50 °C for 1 h (Fig. 3), and exhibited good long-term thermostability in both adjuvanted protein and mRNA-LNP formulations, remaining stable for at least 16 days at 25 °C (Fig.8). This was superior to both the F-protein containing subunit protein formulation and the preF-G mRNA-LNP formulations (Fig.8).

The NsGdel construct was also successfully expressed and purified from Sf9 insect cells in substantial yields, further supporting the scalability of this expression system and its potential suitability for large-scale manufacturing (Fig.9). The advantage of this system is that in the case of new virus strain emerging, only a recombinant baculovirus has to be generated as opposed to a permanent cell-line for CHO expression. While not as rapid as the mRNA-LNP modality, subunit protein formulations have less stringent requirements for temperature storage and distribution in low resource settings.

Overall, the truncated Nipah virus G protein-based designs described in this study enhance protein yield (NsGdel) without compromising thermal stability (Fig.2C,D), reduce mRNA length with improvements in hydrolytic stability (Fig.7E-H), and increase *in vitro* expression (mRNA-Gdel) (Fig.4C), collectively contributing to reduced manufacturing costs and ease of deployment. Notably, these constructs elicit neutralization titers comparable to full-length G protein-based immunogens against recent NiV strains without the inclusion of the F protein (Fig.6), thereby potentially reducing vaccine complexity and simplifying the manufacturing process.

## Acknowledgements

The authors also thank the Indian Institute of Science for providing the opportunities to conduct this work. The authors also acknowledge the Centre of Excellence for anti-viral and anti-bacterial drug discovery and development at NIPER Mohali financially supported through PRIP scheme by Department of Pharmaceuticals, Government of India. The authors acknowledge the support from the Director, ICMR-National Institute of Virology, Pune and the technical support received from Deepak Mali for the neutralization assay. M.N. acknowledges the Ministry of Education, Govt. of India (PMRF ID:0201020) doctoral fellowship. R.V. is a JC Bose Fellow of Department of Science and Technology, Govt. of India. S.B. acknowledges MHRD for fellowship. C.S acknowledges DST-INSPIRE.

## Author contributions

CRediT: Manish Nag: Conceptualization, Investigation, Methodology, Visualization, Writing-original draft, Writing-review & editing; Chanchal Sharma: Investigation, Methodology, Visualization, Writing-review & editing; Raju S Rajmani: Investigation, Methodology, Visualization, Writing-review & editing; Riya Sah: Investigation, Methodology, Visualization, Writing-review & editing; Monica Thakur: Investigation, Methodology, Visualization, Writing-review & editing; Sourav Baidya: Methodology, Writing-review & editing; Megha Seetharam: Investigation, Methodology, Visualization; Sreelekshmy Mohandas: Investigation, Methodology, Visualization, Writing-review & editing; Pragya Dhruv Yadav: Methodology, Visualization, Writing-review & editing; Randhir Singh: Investigation, Methodology, Visualization, Writing-review & editing; Rajesh P Ringe: Methodology, Visualization, Writing-review & editing; Mrinmoy De: Methodology, Writing-review & editing; Raghavan Varadarajan: Conceptualization, Funding acquisition, Methodology, Visualization, Supervision, Project administration, Writing -review& editing.

## Data availability statement

All relevant data are included in the article and/or the Supplementary Information.

* The authors report generative AI was not used in their research or preparation of this manuscript.

