## Supplementary info for "A Stalk-Truncated Nipah Virus G Immunogen Elicits Durable Neutralizing Antibody Responses in Thermostable Protein and mRNA-LNP Vaccine Platforms"

### Supplementary Materials

#### ***Materials and methods***

##### *Expression and purification of recombinant proteins*

Immunogens are designed based on NiV Malaysia strain (GenBank: AY029767.1). Mammalian codon optimisation of all sequences was performed at TWIST Biosciences (USA). A 10X Histidine tag was fused to the N terminus of the G protein-based immunogens and to the C terminus of the F protein-based immunogens. The designed immunogens also included an HRV3C protease site (LEVLFQGP) between the Histidine tag and the protein sequence for tag removal after purification. All the proteins were expressed by transient transfection in Expi293F™ cells according to the manufacturer’s guidelines (Gibco, ThermoFisher Scientific). Briefly, Expi293F™ cells were adjusted to a density of $3 \times 10^6$ cells/mL prior to transfection. Plasmid DNA was complexed with ExpiFectamine 293 following the manufacturer’s instructions and introduced into the cells by transient transfection. Enhancer 1 and Enhancer 2 were added 16 hours post-transfection. Culture supernatants were harvested five days later, and the recombinant proteins were purified using Ni-NTA affinity chromatography with Ni Sepharose 6 Fast Flow resin (GE Healthcare, Chicago, IL, USA). The clarified culture supernatant was incubated with Ni–NTA Fast Flow resin, pre-equilibrated with 1× PBS (pH=7.4), for 6–8 h at 4 °C to allow protein binding. The resin was subsequently washed with 20 column volumes of wash buffer (1× PBS supplemented with 25 mM imidazole, pH 7.4) to remove non-specifically bound proteins. Target proteins were eluted using PBS containing 500 mM imidazole (pH 7.4) and then dialyzed against 1× PBS using a 10 kDa molecular weight cut-off membrane (Amicon® Ultra Centrifugal Filter, 10 kDa MWCO, Millipore). For monoclonal antibody (mAb) expression, Expi293F™ cells were co-transfected with heavy- and light-chain expression plasmids at a 1:1 ratio. Culture supernatants were harvested five days post-transfection. Antibodies were purified from the supernatant using Protein A/G affinity chromatography, followed by dialysis into phosphate-buffered saline (1× PBS pH 7.4). for storage. Protein purity was assessed by SDS-PAGE and concentrations were determined using a NanoDrop spectrophotometer.

##### *Thermal unfolding experiments*

Thermal unfolding of the purified proteins in PBS (pH-7.4) was assessed using nano-differential scanning fluorimetry (nanoDSF; Prometheus NT.48) over a temperature range of 20–95 °C at a scan rate of 1 °C/min, as previously described [1]. Measurements were performed at 100% LED power following an initial discovery scan, with fluorescence signal counts at 350 nm ranging between 5000 and 10000.

##### *Size Exclusion Chromatography (SEC)*

Size-exclusion chromatography was performed using a Superose™ 6 analytical column equilibrated with 1X-PBS (pH 7.4). Approximately 100–200 μg of purified protein was injected per run, and elution profiles were monitored at 219 nm using a Bio-Rad NGC chromatography system at a flow rate of 0.4 mL/min.

##### *Negative-Stain Electron Microscopy*

For negative-stain transmission electron microscopy (NS-TEM), NsGdel-Fab complex and sPF protein were purified by size-exclusion chromatography on a Superose™ 6 column (GE Healthcare) equilibrated with 1× PBS (pH-7.4). For grid preparation, 3 μL of purified sample was applied to glow-discharged, carbon-coated copper grids and incubated for 30 s. Excess sample was blotted off, and grids were stained with 1% (w/v) uranyl acetate for 25 s.

Micrographs were acquired at room temperature using a Tecnai T12 transmission electron microscope equipped with a $LaB_6$ filament operating at 120 kV. Images were recorded with a side-mounted Olympus VELITA (2K × 2K) CCD camera at a calibrated pixel size of 1.92 Å at the specimen level.

##### *2D Classification and Single-Particle Analysis*

Reference-free 2D alignment and classification were performed using EMAN2.3 software package. Particles were manually picked from micrographs and extracted using e2boxer.py in EMAN2.3, yielding approximately 5,000 particles across two datasets. Reference-free 2D class averages were generated using EMAN2.3 with particle projections classified into 30 distinct classes.

##### *Biolayer Interferometry Experiment*

Biolayer interferometry (BLI) measurements were performed on Octet®R8e instrument (Sartorius) using protein G biosensors (Sartorius). All experiments were conducted at 25 °C with a standard kinetics acquisition rate and a plate-shaking speed of 1000 rpm. Monoclonal antibodies (anti-NiV-G antibody-m102.4 and anti-NiV-F antibody 4H3) were immobilized onto Protein G biosensors, followed by a 60 s equilibration step in 1× PBS (pH-7.4) to establish a baseline. The sensors were then transferred to wells containing NiV G or F protein derivatives at varying concentrations in 1× PBS to monitor the association phase for 200s. Dissociation was measured for 600 s by transferring the antibody-loaded sensors into buffer-only wells. Antigen-specific binding responses were obtained by subtracting signals from reference sensors run in parallel with 1× kinetics buffer (1x PBS with 0.05% Tween-20). The resulting binding curves were analyzed and fitted using a 1:1 binding model using Sartorius Octet®R8e Data Analysis software.

##### *mRNA synthesis and in vitro expression*

mRNAs encoding Nipah virus antigens were codon optimized and synthesized by *in vitro* transcription using T7 RNA polymerase through an optimized protocol, with complete substitution of uridine by N1-methyl-pseudouridine. Transcription was performed from a DNA template comprising the antigen open reading frame flanked by 5′ and 3′ untranslated regions (UTRs) and a genetically encoded poly(A) tail. Briefly, 1 μg of linearized DNA template was added to NTPs (final concentration of 10 mM each) and a co-transcriptional cap analogue, CleanCap® Reagent AG (final conc.8 mM) in IVT buffer, followed by the addition of T7 RNA polymerase. The reaction was incubated at 37 °C for 2 h. Finally, the RNA was purified by lithium chloride (LiCl) precipitation.

For *in vitro* expression analysis, mRNA encoding the NiV immunogens were transfected into HEK293T cells using Lipofectamine™ 3000, and cell surface expression was assessed 24 h post-transfection by flow cytometry. Briefly, $0.4 \times 10^6$ cells per tube were incubated with either 50 nM m102.4 (anti-G antibody) or 200 nM 4H3 (anti-F-antibody) for 30 min at 4 °C. Following washing with 1× PBS, cells were stained with Alexa Fluor™ 633-conjugated anti-human IgG secondary antibody (Invitrogen, Catalog # A-21091) at a 1:1200 dilution for 30 min at 4 °C. Cells were subsequently washed with 1× PBS and analyzed using a BD Accuri C6 flow cytometer.

##### *mRNA-LNP formulation and characterization.*

mRNA was diluted in citrate buffer (pH 3.0) to the desired concentration and encapsulated into lipid nanoparticles (LNPs) via a modified ethanol-drop nanoprecipitation method. Lipid components, comprising ionizable lipid (ALC-0315), DSPC, cholesterol, and PEG-lipid at a molar ratio of 46.3:1.6:42.7:9.4, were dissolved in ethanol and rapidly mixed with an aqueous phase containing mRNA in 50 mM sodium citrate buffer (pH 4.0) at a 3:1 (aqueous:ethanol) ratio using the KNAUER IJM Nanoscaler instrument. Formulation was performed at an N/P ratio of 3, defined as the ratio of ionizable lipid amine groups to mRNA phosphate groups.

Particle size and polydispersity of the mRNA-LNPs were measured by dynamic light scattering (DLS) using a Malvern Zetasizer Nano ZS. mRNA encapsulation efficiency was quantified using the Quant-iT RiboGreen RNA assay based on dye binding to unencapsulated RNA. The integrity of encapsulated mRNA was assessed by lysing LNPs with 2% Triton X-100 in TE buffer (pH 7.4), followed by analysis on a 1% agarose gel.

##### *Mice immunization study*

All animal studies were approved by the Institutional Animal Ethics Committee (IAEC no. CAF/Ethics/980/2023). Female C57BL/6 mice (6–8 weeks of age; $n = 5$ per group) were immunized via the intramuscular route with NiV immunogens. Protein immunogens (10 μg per mouse in 100 μL of 1× PBS, pH 7.4) were formulated with SWE adjuvant at a 1:1 (v/v) antigen-to-adjuvant ratio (Sepivac SWE Batch No. 200915012131, Cat. No. 80748J, SEPPIC SA), while the immunizations were administered on day 0 (prime) and day 21 (boost). For the cocktail group, mice received 10 μg of each component as specified. Blood samples were collected prior to immunization and at defined time points following prime (day 14) and boost (day 35 and day 240) for serum isolation. At study termination, animals were euthanized by isoflurane overdose (5%), followed by cervical dislocation.

##### *Enzyme-Linked Immunosorbent Assay (ELISA)*

Briefly, 96-well plates were coated with His-tagged NsG or sPF proteins (4 μg/mL) for 1 h at 25 °C. Plates were then blocked with 1× PBS containing 3% skimmed milk for 1 h at 25 °C. Mouse sera were serially diluted in PBST (1× PBS supplemented with 3% skimmed milk and

0.05% Tween-20) using 4-fold dilutions across eight points and incubated on the coated plates for 1 h at 25 °C. Following three washes with PBST, HRP-conjugated secondary antibody (Cat A4416, Sigma-Aldrich) was added and incubated for 1 h at 25 °C. Plates were washed again three times with PBST, and color development was achieved using 3,3′,5,5′-tetramethylbenzidine (TMB) substrate (Sigma-Aldrich, Cat #860336). The reaction was terminated with 2M $H_2SO_4$, and absorbance was measured at 450 nm using an ELISA plate reader (Thermo Scientific Varioskan Flash). Endpoint titers were defined as the highest serum dilution yielding an optical density at least two-fold above that of the negative control (blocked wells without serum).

##### *Pseudoviral Neutralisation assay*

Neutralization assay was performed using Nipah pseudovirus in HEK293T cells [2]. The pseudovirus was prepared by transient transfection of HEK293T cells with FΔ25, GΔ33, pCCNanoLuc/GFP and $\text{pHIV-1}_{\text{NL}}\text{GagPol}$ plasmids in a 1:1:1:2 ratio using PEI-40KDa at a 1:3 (DNA: PEI-Polyethyleneimine) ratio [3,4]. After 48 hours, the transfection supernatant was harvested, spun at 5000 rpm for 10 minutes, and further clarified by passing through a 0.45 μm filter. The virus supernatant was aliquoted and stored at -80 °C until further use. The infectious titer of the stored virus supernatant was assessed in HEK293T cells in a 96-well plate by infecting $1.5 \times 10^4$ cells/well with serially diluted pseudovirus. The infectivity titre was measured after 48 hours by luciferase activity using nano-luciferase substrate (Promega). The virus-only control, in which pseudovirus was added but not the cells, was used as luciferase background control and was subtracted from the infectivity values.

For pseudoviral neutralization studies, sera were 3-fold serially diluted in 50 μl media (Gibco Advanced DMEM with 5% FBS and 1X Glutamax) in a 96-well plate. The pseudovirus stock was diluted in medium to adjust the infectious titer to $1 \times 10^6$ relative luminescence unit (RLU) and 50 μl diluted virus was mixed with the serum dilutions. The plate was incubated at $37^0$C for 1 hour before adding 100 μl 293T cells ($1.5 \text{ x } 10^4$/well) along with the DEAE-dextran at a 15 μg/ml concentration in the final volume of 200 μl. The plate was incubated for 48 hours and infection was measured using nano-luciferase substrate. The infection without serum was considered as 100%, and the reduction in infection by sera was calculated with reference to this control. Each plate contained virus-only and cell-only controls to subtract the basal nano-luciferase background from experimental wells. The neutralization curves were plotted using a non-linear function to calculate the serum dilution at which 50% reduction in infection was achieved ($ID_{50}$).

##### *Live virus microneutralization assay*

The live virus neutralization test was performed at the Biosafety Level-4 facility of ICMR National Institute of Virology, Pune. The assay was conducted using Vero-CCL-81 (ATCC, USA) cell monolayers in 96-well tissue culture plates (Corning, USA). Mouse serum samples (n=29) were heat-inactivated at 56°C for 30 minutes, and two-fold dilutions (starting at an initial dilution of 1:20) of the mouse sera were prepared using sterile Minimum Essential Medium (MEM) (Himedia, India) with 2% fetal bovine serum (Himedia, India). Anti-Nipah IgG- positive (polyclonal sera generated in mice using formalin-inactivated Nipah virus antigen) and negative mouse sera served as positive and negative controls, respectively. Nipah virus (GenBank accession ID: MH523642.1) at 100 $TCID_{50}$/0.1 mL was added to the diluted mouse serum samples and incubated at 37°C for 1 hour in a $CO_2$ incubator. Following incubation, 100 microliters of the virus–serum mixture was transferred to the Vero cell monolayer in 96-well plates. Each sample was assayed in duplicate. Sterile MEM was added to the cell control wells, and only virus was added to the virus control wells. The plates were incubated in a $CO_2$ incubator for 7 days. At the end of the incubation period, virus-serum mixture/MEM was decanted from each well, and the 0.1% Amido black stain was added. After 30 minutes’ incubation, wells were rinsed, and plates were dried. The neutralisation titer was determined based on the cytopathic changes. The endpoint titer was defined as the reciprocal of the highest serum dilution that exhibited complete virus neutralization (i.e., absence of cytopathic effect).

##### *Intracellular Cytokine Staining and Flow Cytometry for T cell responses*

Splenocytes ($1 \times 10^6$ cells/well) were stimulated with overlapping 15-mer peptides spanning either the G or F protein sequence (1 µg/mL per peptide; JPT) or cultured in medium alone, with anti-mouse CD28 antibody (1 µg/mL; BD Pharmingen) as indicated. After 2 h at 37 °C, GolgiPlug™ (BD Biosciences) was added, followed by incubation for 16 h at 37 °C with 5% $CO_2$.Cells were harvested by centrifugation (600 × g, 5 min, 4 °C), washed with PBS, and stained with LIVE/DEAD™ viability dye (1:1,000; Life Technologies) for 15 min at 4 °C. Following washing and Fc blocking with anti-CD16/32, cells were stained for surface markers using anti-CD3ε-PE/Cy7 (1:400), anti-CD8α-BV605 (1:400), and anti-CD4-PerCP/Cy5.5 (1:800; BioLegend). Cells were then fixed and permeabilized using Cytofix/Cytoperm™ (BD Biosciences) for 30 min, followed by intracellular staining for IL-2, IL-4, IL-5, and IFN-γ with fluorophore-conjugated antibodies (1:200) for 30 min at room temperature. After two washes with Perm/Wash buffer, cells were resuspended in 300 µL PBS. Data were acquired using a CytoFLEX LX flow cytometer. Compensation was performed using ArC™ Amine Reactive Compensation Beads (Invitrogen) and UltraComp Compensation Beads (Thermo Fisher Scientific). Data were analyzed using CytExpert software.

##### *Biolayer interferometry competition assay*

The competition assay was performed following the published protocol [5]. Briefly, NsGdel was captured onto Ni-NTA biosensors (ForteBio) to a loading level of 0.5 nm. The biosensors were subsequently incubated with serum samples diluted 1:15 for 900 s to allow antibody binding to the immobilized antigen. Following two washing steps of 60 s each, the biosensors were exposed to 400 nM EphrinB2-Fc for 600 s to assess its binding in the presence of serum-bound antibodies. The extent of inhibition of EphrinB2-Fc binding was determined by subtracting the binding response obtained following preincubation with sera from vaccinated animals from that obtained with sera from empty-vector-immunized controls. Data were processed and analyzed using Octet Data Analysis Software (version 12.0).

##### *Expression and purification of NsGdel from insect cell*

A codon-optimized sequence encoding NsGdel was commercially synthesized by Twist Bioscience. The gene was inserted into the pFastBac1 vector at the EcoRI and HindIII restriction sites downstream of an expression cassette containing the GP67 signal peptide, an N-terminal 10×His tag, and an HRV3C protease cleavage site. Following sequence confirmation, the recombinant plasmid was introduced into DH10Bac competent cells for bacmid generation.Purified recombinant bacmid DNA was transfected into suspension-adapted Sf9 cells using ExpiSf transfection reagent. The culture supernatant was collected seven days after transfection to obtain the initial (P0) baculovirus stock. Subsequent virus amplification was performed by infecting Sf9 cells with P0 and P1 stocks at 10% (v/v) and 1% (v/v), respectively, to generate P1 and P2 virus stocks. Cells were harvested three days post-infection to evaluate protein expression.The secreted His-tagged NsGdel protein was isolated from the culture supernatant by Ni-NTA affinity purification. The purified protein was subsequently dialyzed against 1× PBS (pH 7.4) and concentrated using a centrifugal filter with a 30 kDa molecular-weight cutoff.

#### *Statistical analysis*

Statistical analyses were performed using GraphPad Prism version 9.0.0. ELISA binding, neutralization titers, and T-cell responses (Figs. 5–7) were compared using one-way ANOVA followed by Tukey’s multiple-comparisons test for groups with equal variances, or Welch’s ANOVA (Brown–Forsythe and Welch ANOVA) followed by Dunnett’s T3 multiple-comparisons test for groups with unequal variances. Statistical significance was defined as $P < 0.05$ (*), $P < 0.01$ (**), $P < 0.001$ (***), and $P < 0.0001$ (****).

### *Supplementary Figures*

**Figure S1**

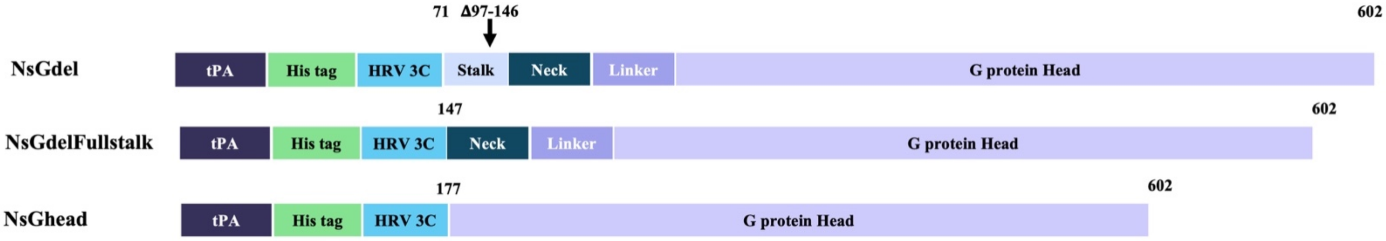


**Figure S2**

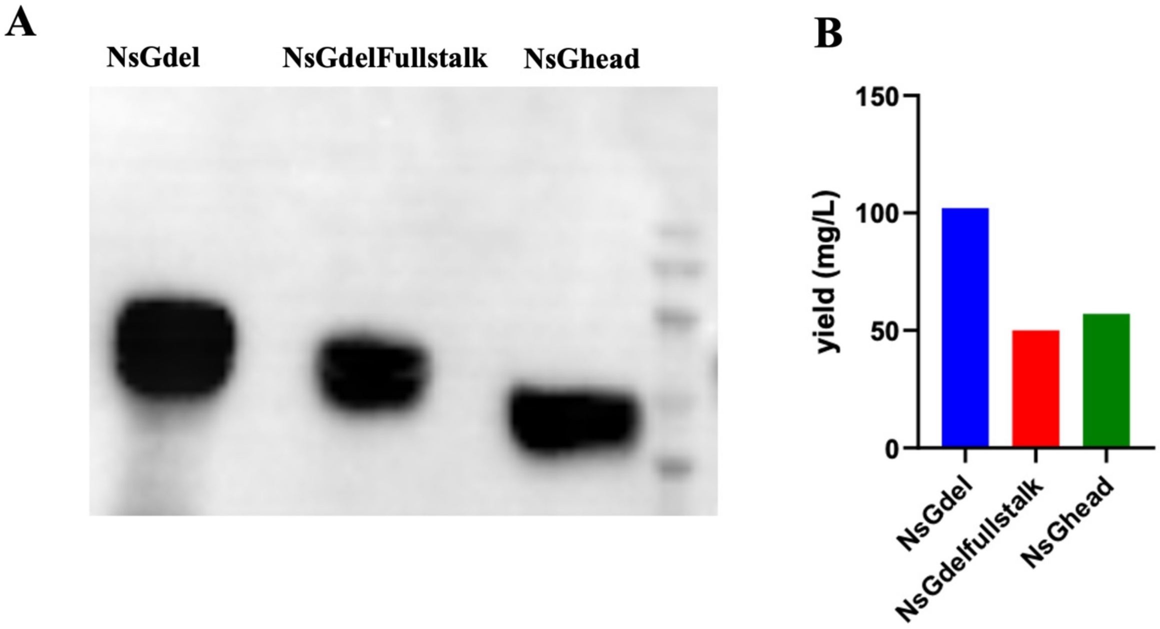

### Figure S3

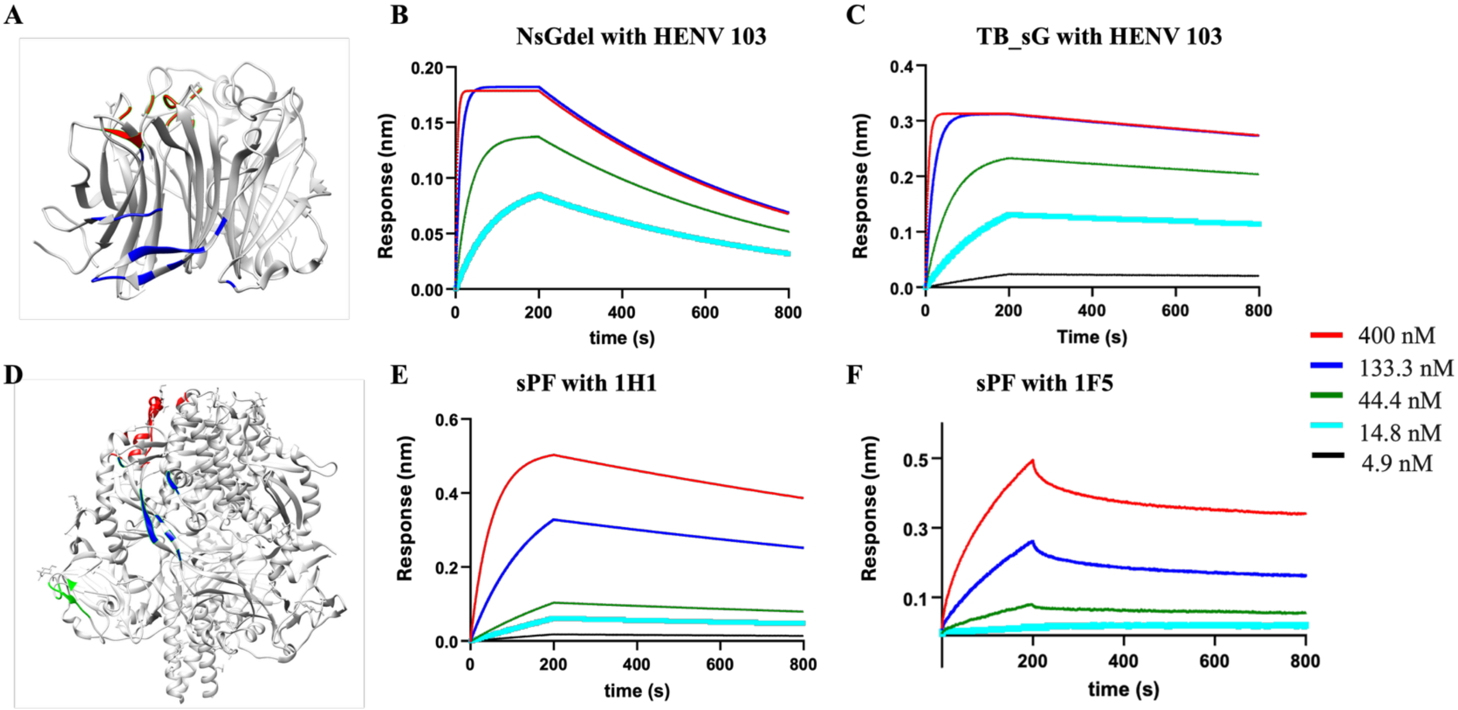


A
B
NsGdel with HENV 103
Response (nm)
0.20
0.15
0.10
0.05
0.00
0 200 400 600 800
time (s)
C
TB_sG with HENV 103
Response (nm)
0.4
0.3
0.2
0.1
0.0
0 200 400 600 800
Time (s)
D
E
sPF with 1H1
Response (nm)
0.6
0.4
0.2
0.0
0 200 400 600 800
time (s)
F
sPF with 1F5
Response (nm)
0.5
0.3
0.1
200 400 600 800
time (s)
400 nM
133.3 nM
44.4 nM
14.8 nM
4.9 nM

**Figure S4**

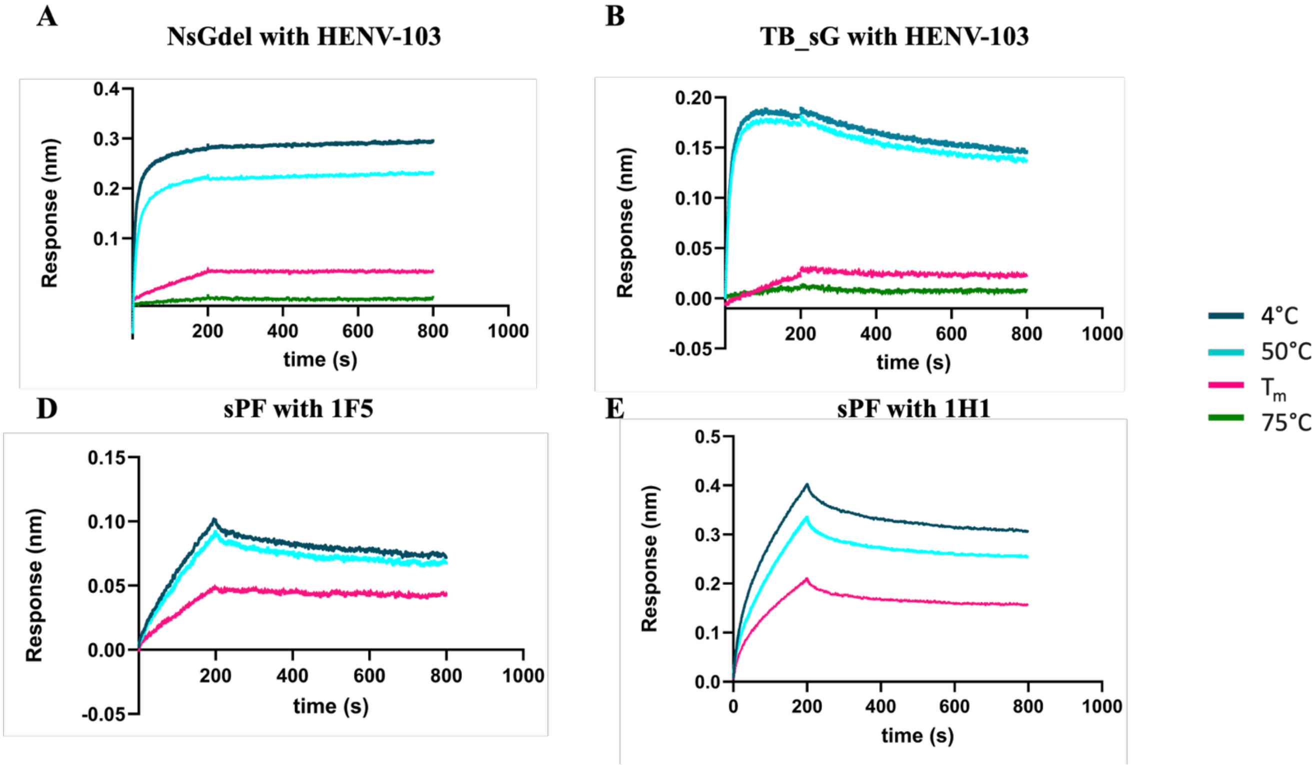

A
NsGdel with HENV-103
Response (nm)
0.4
0.3
0.2
0.1
200 400 600 800 1000
time (s)
B
TB_sG with HENV-103
Response (nm)
0.20
0.15
0.10
0.05
0.00
-0.05
200 400 600 800 1000
time (s)
D
sPF with 1F5
Response (nm)
0.15
0.10
0.05
0.00
-0.05
200 400 600 800 1000
time (s)
E
sPF with 1H1
Response (nm)
0.5
0.4
0.3
0.2
0.1
0.0
0 200 400 600 800 1000
time (s)
4°C
50°C
$T_m$
75°C

### Figure S5

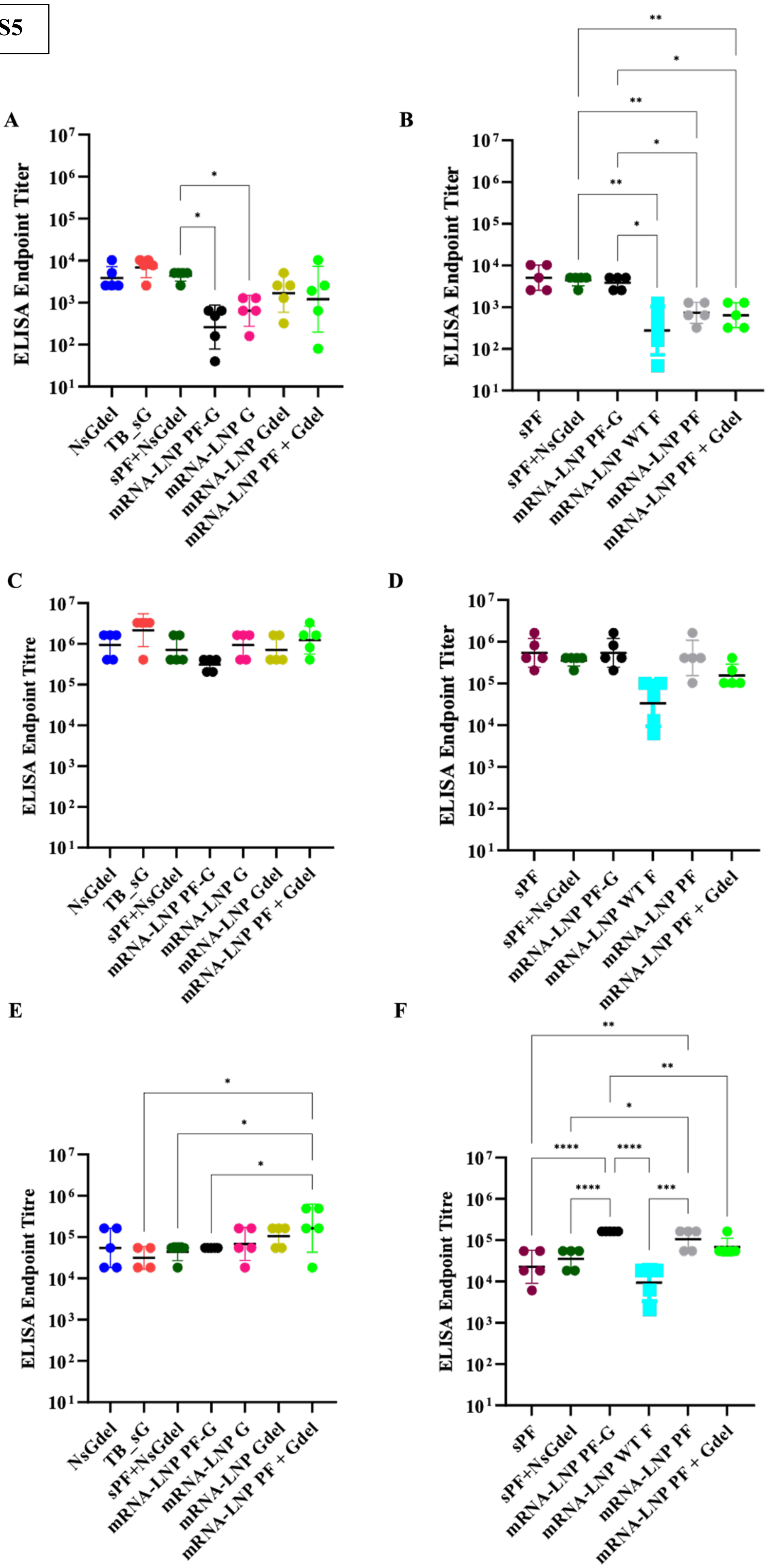

A
ELISA Endpoint Titer
$10^7$ $10^6$ $10^5$ $10^4$ $10^3$ $10^2$ $10^1$
* *
NsGdel
TB_sG
sPF+NsGdel
mRNA-LNP PF-G
mRNA-LNP G
mRNA-LNP Gdel
mRNA-LNP PF + Gdel
B
ELISA Endpoint Titer
$10^7$ $10^6$ $10^5$ $10^4$ $10^3$ $10^2$ $10^1$
** * ** * ** *
sPF
sPF+NsGdel
mRNA-LNP PF-G
mRNA-LNP WT F
mRNA-LNP PF
mRNA-LNP PF + Gdel
C
ELISA Endpoint Titre
$10^7$ $10^6$ $10^5$ $10^4$ $10^3$ $10^2$ $10^1$
NsGdel
TB_sG
sPF+NsGdel
mRNA-LNP PF-G
mRNA-LNP G
mRNA-LNP Gdel
mRNA-LNP PF + Gdel
D
ELISA Endpoint Titer
$10^7$ $10^6$ $10^5$ $10^4$ $10^3$ $10^2$ $10^1$
sPF
sPF+NsGdel
mRNA-LNP PF-G
mRNA-LNP WT F
mRNA-LNP PF
mRNA-LNP PF + Gdel
E
ELISA Endpoint Titre
$10^7$ $10^6$ $10^5$ $10^4$ $10^3$ $10^2$ $10^1$
* * *
NsGdel
TB_sG
sPF+NsGdel
mRNA-LNP PF-G
mRNA-LNP G
mRNA-LNP Gdel
mRNA-LNP PF + Gdel
F
ELISA Endpoint Titre
$10^7$ $10^6$ $10^5$ $10^4$ $10^3$ $10^2$ $10^1$
** ** * **** **** **** ***
sPF
sPF+NsGdel
mRNA-LNP PF-G
mRNA-LNP WT F
mRNA-LNP PF
mRNA-LNP PF + Gdel

**Figure S6**

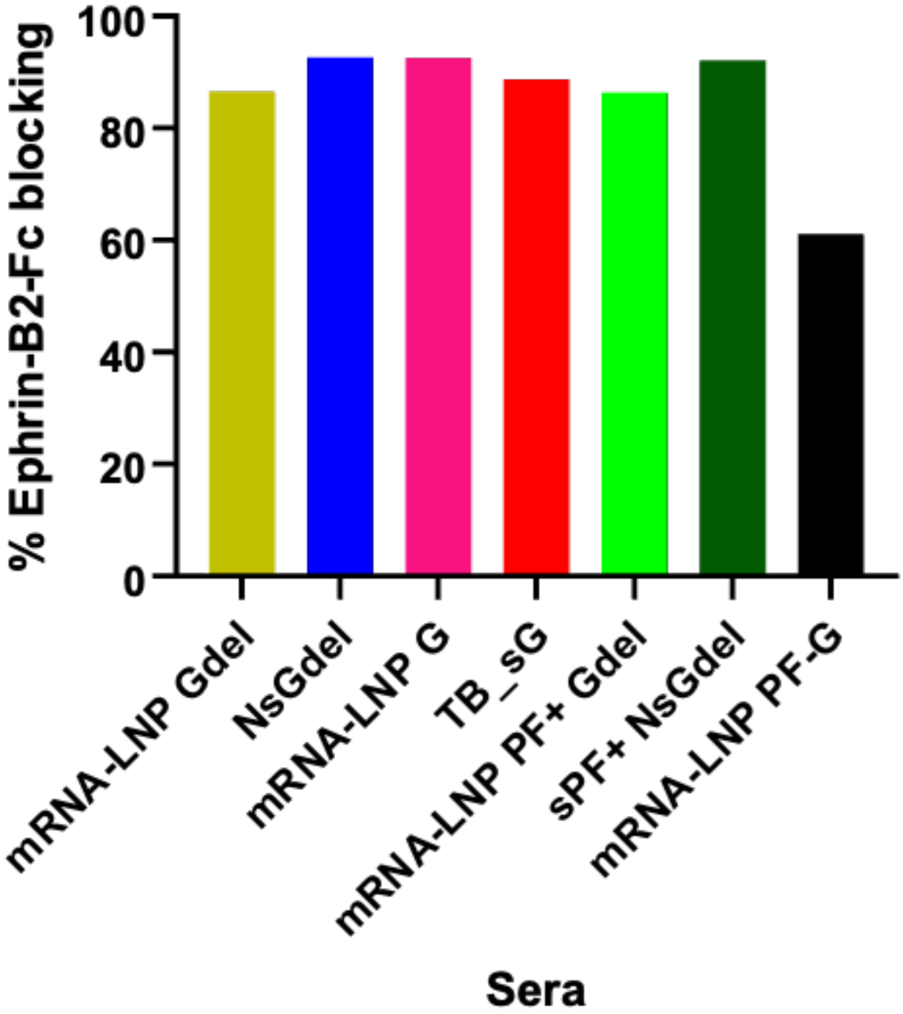

% Ephrin-B2-Fc blocking
100
80
60
40
20
0
mRNA-LNP Gdel
NsGdel
mRNA-LNP G
TB_sG
mRNA-LNP PF+ Gdel
sPF+ NsGdel
mRNA-LNP PF-G
Sera

### Figure S7

```
NiV G  Kerala 2023     MPTESKKVRFENTASDKGKNPSKVIKSYYGTMDIKKINEGLLDSKILSAFNTVIALLGSIVIIVMNIMII  70
NiV G Malaysia 1999    MPAENKKVRFENTTSDKGKIPSKVIKSYYGTMDIKKINEGLLDSKILSAFNTVIALLGSIVIIVMNIMII  70
NiV G Bangladesh 2025  MPTESKKVRFENTASDKGKNPSKVIKSYYGTMDIKKINEGLLDSKILSAFNTVIALLGSIVIIVMNIMII  70

NiV G  Kerala 2023     QNYTRSTDNQAMIKDALQSIQQQIKGLADKIGTEIGPKVSLIDTSSTITIPANIGLLGSKISQSTASINE  140
NiV G Malaysia 1999    QNYTRSTDNQAVIKDALQGIQQQIKGLADKIGTEIGPKVSLIDTSSTITIPANIGLLGSKISQSTASINE  140
NiV G Bangladesh 2025  QNYTRSTDNQAMIKDALQSIQQQIKGLADKIGTEIGPKVSLIDTSSTITIPANIGLLGSKISQSTASINE  140

NiV G  Kerala 2023     NVNEKCKFTLPPLKIHECNISCPNPLPFREYKPQTEGVSNLVGLPNNICLQKTSNQILKPKLISYTLPVV  210
NiV G Malaysia 1999    NVNEKCKFTLPPLKIHECNISCPNPLPFREYRPQTEGVSNLVGLPNNICLQKTSNQILKPKLISYTLPVV  210
NiV G Bangladesh 2025  NVNERCKFTLPPLKIHECNISCPNPLPFREYKPQTEGVSNLVGLPNNICLQKTSNQILKPKLISYTLPVV  210

NiV G  Kerala 2023     GQSGTCITDPLLAMDEGYFAYSHLERIGSCSRGVCKQRIIGVGEVLDRGDEVPSLFMTNVWTPSNPNTVY  280
NiV G Malaysia 1999    GQSGTCITDPLLAMDEGYFAYSHLERIGSCSRGVSKQRIIGVGEVLDRGDEVPSLFMTNVWTPPNPNTVY  280
NiV G Bangladesh 2025  GQSGTCITDPLLAMDEGYFAYSHLEKIGSCSRGVSKQRIIGVGEVLDRGDEVPSLFMTNVWTPSNPNTVY  280

NiV G  Kerala 2023     HCSAVYNSEFYYVLCAVSVVGDPILNSTYWSGSLMMTRLAVKPKNNGESYNQHQFALRNIEKGMYDKVMP  350
NiV G Malaysia 1999    HCSAVYNNEFYYVLCAVSTVGDPILNSTYWSGSLMMTRLAVKPKSNGGGYNQHQLALRSIEKGRYDKVMP  350
NiV G Bangladesh 2025  HCSAVYNNEFYYALCAVSVVGDPILNSTYWSGSLMMTRLAVKPKNNGESYNQHQFALRNIEKGKYDKVMP  350

NiV G  Kerala 2023     YGPSGIKQGDTLYFPAVGFLVRTEFKYNDSNCPVAKCQYSKPENCRLSMGIRPNSHYILRSGLLKYNLSD  420
NiV G Malaysia 1999    YGPSGIKQGDTLYFPAVGFLVRTEFKYNDSNCPITKCQYSKPENCRLSMGIRPNSHYILRSGLLKYNLSD  420
NiV G Bangladesh 2025  YGPSGIKQGDTLYFPAVGFLVRTEFKYNDSNCPIAECQYSKPENCRLSMGIRPNSHYILRSGLLKYNLSD  420

NiV G  Kerala 2023     EENSKIIFIEISDQRLSIGSPSKIYDSLGQPVFYQASFSWDTMIKFGDVQTVNPLVVNWRDNTVISRPGQ  490
NiV G Malaysia 1999    GENPKVVFIEISDQRLSIGSPSKIYDSLGQPVFYQASFSWDTMIKFGDVLTVNPLVVNWRNNTVISRPGQ  490
NiV G Bangladesh 2025  EENSKIVFIEISDQRLSIGSPSKIYDSLGQPVFYQASFSWDTMIKFGDVQTVNPLVVNWRDNTVISRPGQ  490

NiV G  Kerala 2023     SQCPRFNTCPEVCWEGVYNDAFLIDRINWISAGVFLDSNQTAENPVFTVFKDNEVLYRAQLASEDTNAQK  560
NiV G Malaysia 1999    SQCPRFNTCPEICWEGVYNDAFLIDRINWISAGVFLDSNQTAENPVFTVFKDNEILYRAQLASEDTNAQK  560
NiV G Bangladesh 2025  SQCPRFNKCPEVCWEGVYNDAFLIDRINWISAGVFLDSNQTAENPVFTVFKDNEVLYRAQLASEDTNAQK  560

NiV G  Kerala 2023     TITNCFLLKNKIWCISPVQIYDTGDNVIRPKLFAVKIPEQCT  602
NiV G Malaysia 1999    TITNCFLLKNKIWCISLVEIYDTGDNVIRPKLFAVKIPEQCT  602
NiV G Bangladesh 2025  TITNCFLLKNKIWCISLVEIYDTGDNVIRPKLFAVKIPEQCT  602
```

### Figure S8

```
NiV F Kerala 2023      MAVILNKRYYSNLLLLILMISECSVGILHYEKLSKIGLVKGITRKYKIKSNPLTKDIVIKMIPNVSNMSQ  70
NiV F Malaysia 1999    MVVILDKRCYCNLLILILMISECSVGILHYEKLSKIGLVKGVTRKYKIKSNPLTKDIVIKMIPNVSNMSQ  70
NiV F Bangladesh 2025  MAVILNKRYYSNLLILILMISECSVGILHYEKLSKIGLVKGITRKYKIKSNPLTKDIVIKMIPNVSNMSQ  70

NiV F Kerala 2023      CTGSVMENYKTRLNGILTPIKGALEIYKNNTHDLVGDVRLAGVIMAGVAIGIATAAQITAGVALYEAMKN  140
NiV F Malaysia 1999    CTGSVMENYKTRLNGILTPIKGALEIYKNNTHDLVGDVRLAGVIMAGVAIGIATAAQITAGVALYEAMKN  140
NiV F Bangladesh 2025  CTGSVMENYKTRLNGILTPIKGALEIYKNNTHDLVGDVRLAGVIMAGVAIGIATAAQITAGVALYEAMKN  140

NiV F Kerala 2023      ADNINKLKSSIESTNEAVVKLQETAEKTVYVLTALQDYINTNLVPTIDKISCKQTELSLDLALSKYLSDL  210
NiV F Malaysia 1999    ADNINKLKSSIESTNEAVVKLQETAEKTVYVLTALQDYINTNLVPTIDKISCKQTELSLDLALSKYLSDL  210
NiV F Bangladesh 2025  ADNINKLKSSIESTNEAVVKLQETAEKTVYVLTALQDYINTNLVPTIDKISCKQTELSLDLALSKYLSDL  210

NiV F Kerala 2023      LFVFGPNLQDPVSNSMTIQAISQAFGGNYETLLRTLGYATEDFDDLLESDSITGQIIYVDLSGYYIIVRV  280
NiV F Malaysia 1999    LFVFGPNLQDPVSNSMTIQAISQAFGGNYETLLRTLGYATEDFDDLLESDSITGQIIYVDLSSYYIIVRV  280
NiV F Bangladesh 2025  LFVFGPNLQDPVSNSMTIQAISQAFGGNYETLLRTLGYATEDFDDLLESDSITGQIIYVDLSGYYIIVRV  280

NiV F Kerala 2023      YFPILTEIQQAYIQELLPVSFNNDNSEWISIVPNFILVRNTLISNIEIGFCLITKRSVICNQDYATPMTN  350
NiV F Malaysia 1999    YFPILTEIQQAYIQELLPVSFNNDNSEWISIVPNFILVRNTLISNIEIGFCLITKRSVICNQDYATPMTN  350
NiV F Bangladesh 2025  YFPILTEIQQAYIQELLPVSFNNDNSEWISIVPNFILVRNTLISNIEIGFCLITKRSVICNQDYATPMTN  350

NiV F Kerala 2023      NMRECLTGSTEKCPRELVVSSHVPRFALSNGVLFANCISVTCQCQTTGRAISQSGEQTLLMIDNTTCPTA  420
NiV F Malaysia 1999    NMRECLTGSTEKCPRELVVSSHVPRFALSNGVLFANCISVTCQCQTTGRAISQSGEQTLLMIDNTTCPTA  420
NiV F Bangladesh 2025  NMRECLTGSTEKCPREMVVSSHVPRFALSNGVLFANCISVTCQCQTTGRAISQSGEQTLLMIDNTTCPTA  420

NiV F Kerala 2023      VLGNVIISLGKYLGSVNYNSEGIAIGPPVFTDKVDISSQISSMNQSLQQSKDYIKEAQRLLDTVNPSLIS  490
NiV F Malaysia 1999    VLGNVIISLGKYLGSVNYNSEGIAIGPPVFTDKVDISSQISSMNQSLQQSKDYIKEAQRLLDTVNPSLIS  490
NiV F Bangladesh 2025  VLGNVIISLGKYLGSVNYNSEGIAIGPPVFTDKVDISSQISSMNQSLQQSKDYIKEAQRLLDTVNPSLIS  490

NiV F Kerala 2023      MLSMIILYVLSIASLCIGLITFISFIIVEKKRNTYSRLEDRRVRPTSSGDLYYIGT  546
NiV F Malaysia 1999    MLSMIILYVLSIASLCIGLITFISFIIVEKKRNTYSRLEDRRVRPTSSGDLYYIGT  546
NiV F Bangladesh 2025  MLSMIILYVLSIASLCIGLITFISFIIVEKKRNTYSRLEDRRVRPTSSGDLYYIGT  546
```

#### *Supplementary figure captions*

**Figure S1: Schematic Representation of G Protein Head Domain-Focused Truncated Constructs.** All constructs contain an N-terminal tissue plasminogen activator (tPA) signal peptide to facilitate protein secretion, followed by a His tag for purification and an HRV 3C protease cleavage site for tag removal. NsGdel comprises G protein residues 71-602 with deletion of residues 97-146 within the stalk domain. NsGdelfullstalk includes residues 147-602 with complete removal of the stalk region. NsGhead contains only the head domain corresponding to residues 177-602.

**Figure S2: Expression of all truncated G protein-based constructs.** (A) Western blot analysis of culture supernatants collected from Expi293F™ cells expressing NsGdel, NsGdelfullstalk, and NsGhead prior to purification. (B) Purified Yield of the corresponding purified proteins.

**Figure S3: Assessment of antigenicity preservation of purified immunogens using additional monoclonal antibodies (mAbs).** (A) The epitopes of m102.4 (red) and HENV-103 (blue) are mapped onto the NiV G protein head structure (PDB: 3D11). (B–C) BLI binding curves showing the interaction of purified NsGdel (B) and TB_sG (C) with HENV-103 (anti-G mAb). (D) The epitopes of 1H1 (green), 4H3 (red), and 1F5 (blue) are mapped onto a protomer of the NiV F protein trimer structure (PDB: 7UOP). (E–F) BLI binding curves showing the interaction of purified sPF with 1H1 (E) and 1F5 (F). All BLI measurements were performed in PBS (pH 7.4).

**Figure S4: Evaluation of thermotolerance of purified proteins using additional conformation-specific monoclonal antibodies (mAbs).** Purified proteins were incubated in 1× PBS for 1 h at the indicated temperatures and subsequently cooled to 20 °C before analysis. (A-D) Biolayer interferometry (BLI) binding curves to conformation specific antibodies. NsGdel with HENV-103 (A), TB_sG with HENV-103 (B), sPF with 1F5 (C), sPF with 1H1 (D).

**Figure S5: ELISA endpoint antibody titers.** Sera collected from individual mouse in each group at (A, B) 14 days after the prime immunization, (C, D) 14 days after the booster immunization, and (E, F) 240 days after the booster immunization were analyzed by ELISA to determine endpoint IgG titers against (A, C, E) the full-length NiV G ectodomain and (B, D, F) the full-length prefusion-stabilized NiV F protein. Pre-immune sera and sera obtained from mice immunized with LNP only exhibited endpoint titers of <40.

**Figure S6: Serum-mediated inhibition of EphrinB2-Fc binding to NsGdel.** NsGdel protein was immobilized on biosensors and incubated with pooled sera collected from the indicated immunization groups 14 days after the booster dose. The biosensors were subsequently exposed to EphrinB2-Fc, and the extent of receptor binding was measured by biolayer interferometry (BLI). Serum-mediated inhibition of EphrinB2-Fc binding was determined by subtracting the EphrinB2-Fc binding response obtained following preincubation with sera from vaccinated mice from that obtained following preincubation with sera from LNP-only-immunized mice.

$$\% \text{ Blocking} = (1 - \frac{\text{EphrinB2-Fc binding after preincubation with vaccinated sera}}{\text{EphrinB2-Fc binding after preincubation with LNP only serum}}) \times 100$$

**Figure S7: Sequence conservation of the G proteins from NiV strains used in this study.** Amino acid sequences of the G proteins from the NiV Malaysia strain (GenBank: AY029767.1), NiV Kerala 2023 strain (GenBank: OR820507.1), and NiV Bangladesh 2025 strain (GenBank: PX130164.1) were aligned. Amino acid variations among the three strains are highlighted in purple.

**Figure S8: Sequence conservation of the F proteins from NiV strains used in this study.** Amino acid sequences of the F proteins from the NiV Malaysia strain (GenBank: AY029767.1), NiV Kerala 2023 strain (GenBank: OR820507.1), and NiV Bangladesh 2025 strain (GenBank: PX130164.1) were aligned. Amino acid variations among the three strains are highlighted in purple.
